# The CNOT11 subunit of the mRNA deadenylation complex CCR4-NOT is required for metaphase I during male meiosis in the mouse

**DOI:** 10.64898/2026.12.15.774122

**Authors:** Giulia Perrotta, Kyrylo Krasnykov, Nadège Vernet, Betty Féret, Muriel Klopfenstein, Damien Plassard, Matthieu Jung, Bastien Morlet, Serge Nef, Fabienne Mauxion, Norbert B. Ghyselinck

## Abstract

The timely expression of genes, regulated through coordinated RNA transcription and degradation, is fundamental for spermatogenesis. The CCR4-NOT complex is a major regulator of RNA degradation through shortening of the poly(A) tail. Here, we investigate the role of the CCR4-NOT subunit CNOT11 in Sertoli and germ cells. Conditional deletion of *Cnot11* in Sertoli cells results in vacuolization of the seminiferous epithelium, lipid accumulation, spermatid syncytia, retention of elongated spermatids, and male sterility. Conditional deletion of *Cnot11* in germ cells results in meiotic arrest and male sterility. Although prophase I shows no detectable defects in homologous chromosome pairing, DSB formation, or crossing-over in *Cnot11*-deficient germ cells, spindle architecture is disrupted at metaphase I, leading to cell death. At the molecular level, *Cnot11*-deficient spermatocytes lack phosphorylation of STMN1 at Ser38, a modification involved in microtubule nucleation. At the transcriptome level, *Cnot11* deletion leads to the accumulation of ectopic mRNA and lncRNAs, many of them were not related to spermatogenesis. Taken together, these findings reveal that CNOT11, likely through the CCR4-NOT complex, is essential in Sertoli cells for maintaining seminiferous epithelium architecture and in spermatocytes for limiting the levels of unnecessary coding transcripts and lncRNAs.

## INTRODUCTION

Spermatogenesis is the developmental process by which haploid spermatozoa develop from diploid spermatogonia. Diploid spermatogonia proliferate, differentiate and commit to meiosis as spermatocytes. During meiosis the chromosomes of spermatocytes duplicate, pair and recombine before dividing twice into round spermatids. Spermatids mature into spermatozoa. This complex process is tightly regulated at the transcriptional and post-transcriptional level. The (Carbon Catabolite Repression 4—Negative On TATA-less) CCR4-NOT multi-subunit complex largely contributes to post-transcriptional regulation of gene expression by catalyzing targeted and non-targeted mRNA degradation through deadenylation (*1*, *2*). The metazoan CCR4-NOT complex is composed of ten stably associated subunits anchored on the scaffold subunit 1 (CNOT1): CNOT2, CNOT3, CNOT4, CNOT6 (or its paralog CNOT6L), CNOT7 (or its paralog CNOT8), CNOT9, CNOT10, CNOT11 and CNOT12 (*3*). Several studies show that CCR4-NOT subunits play an important role in spermatogenesis. First, CNOT3 is fundamental for spermatogonial stem cell renewal (*4*). Second, CNOT7 is required in Sertoli cells for lipid metabolism and efficient release of mature spermatids into the lumen of the seminiferous tubules, a process called spermiation (*5*). Last, CNOT4 is required for XY chromosome pairing and meiosis completion (*6*). The CCR4-NOT complex appears therefore instrumental to spermatogenesis, both in Sertoli and germ cells. In the case of CNOT3 and CNOT4 subunits, the effect appears to be linked to a reduced deadenylation of specific mRNAs (*4*, *6*).

CNOT11 is a recently described subunit of the CCR4-NOT complex (*7*). It is evolutionary conserved in eukaryotes, but it does not possess an enzymatic activity on its own. The knockout (KO) of *Cnot11* is embryonic lethal, while its ablation restricted to hepatocytes increases both cell-proliferation and expression of cell division-related genes (*8*). The N-terminal domain of CNOT11 forms a module with CNOT10 that assembles with the scaffold protein CNOT1 (*9*, *10*). As to the C-terminal domain of CNOT11, it recruits other proteins to the complex. For instance, CNOT11 interacts in HEK293 cells with gametogenetin-binding protein 2 (GGNBP2) (*9*). The KO of *Ggnbp2* in mice induces male infertility because of defective differentiation of round spermatids (*11*, *12*), due to altered ubiquitination and methylation of histones (*12*, *13*). In HeLa cells, CNOT11 interacts with another protein called S-phase cyclin A-associated protein in the endoplasmic reticulum (SCAPER). This interaction targets tubulin mRNAs towards the CCR4-NOT complex for degradation in conditions of excess of unpolymerized tubulin heterodimers (*14*, *15*). In Hela cells deprived of SCAPER, tubulin mRNAs accumulate leading to chromosome segregation errors during mitosis (*14*). In keeping with these observations, the KO of *Scaper* in mice induces male sterility, because of an almost complete loss of germ cells (*16*). Human patients carrying biallelic loss-of-function mutations of SCAPER also present a Sertoli cell-only syndrome, and the KO of short spindle 3 (*ssp3*, the ortholog of SCAPER) in *Drosophila melanogaster* leads to male infertility because of defects during meiotic spindle assembly (*17*). All these results suggest that CNOT11 may have important roles in spermatogenesis.

To test for this hypothesis, we generated mutant mice lacking CNOT11 either in Sertoli cells (*Cnot11^SC-/-^*) or in spermatogenic cells (*Cnot11^GC-/-^*). We show that the seminiferous epithelium degenerates in *Cnot11^SC-/-^* and that spermatocytes arrest at the end of meiotic prophase I in *Cnot11^GC-/-^*. The latter correlates with a reduced expression of important metaphase I factors leading to an abnormal shape of the meiotic spindle. Furthermore, ablation of CNOT11 in spermatogenic cells results in the expression of several transcripts not related to spermatogenesis. Taken together, our results indicate that CNOT11 serves in both Sertoli cells and spermatocytes to maintain spermatogenesis.

## RESULTS

### CNOT11 is expressed in spermatogenic and Sertoli cells

To determine in which cell-type(s) CNOT11 is expressed during spermatogenesis, we first checked available transcriptomic data sets (*18*), which indicated that *Cnot11* mRNA is robustly detected in Sertoli cells and in spermatogonia from post-natal day 5 (PND5) onwards, and also at later stages, from spermatocytes to early elongated spermatids. Then, we used a purified anti CNOT11 antibody (*9*) to perform immunohistochemistry (IHC) on adult mouse testis sections. We found that CNOT11 was detected in the cytoplasm of both TUBB3-positive Sertoli cells and DAZL-positive germ cells, from spermatogonia to elongating spermatids, fitting well with mRNA expression data (Fig. 1A-D; Fig S1).

**Fig. 1.**
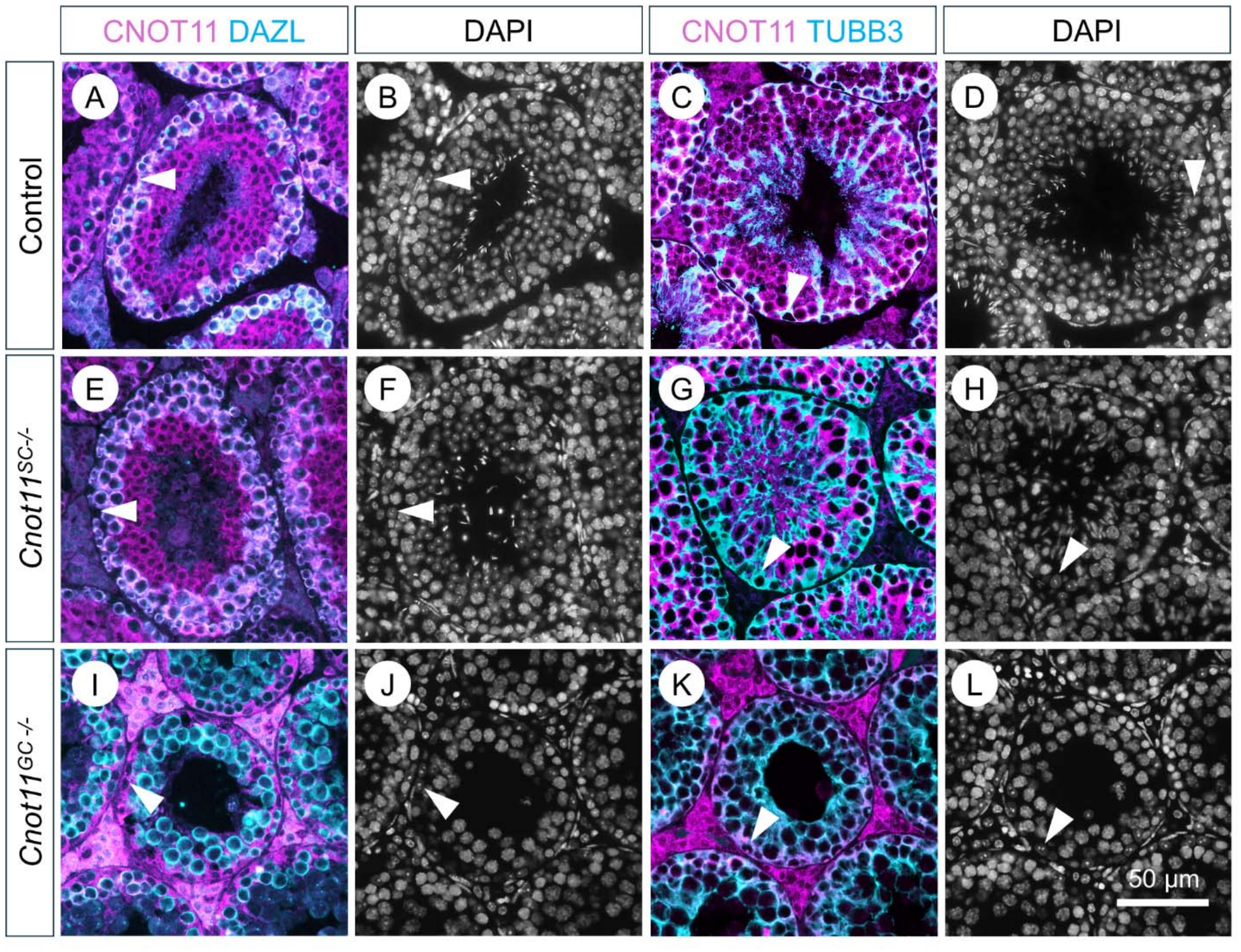
Ablation of CNOT11 in Sertoli or in spermatogenic cells. **(A-D)** Detection of CNOT11 (magenta signal) and DAZL or TUBB3 (cyan signal) on histological sections from 8 weeks-old control testis. (E-L) Detection of the same proteins on testis sections from age-matched mutants deleted of *Cnot11* in Sertoli cells (E-H, *Cnot11^SC^*^-/-^) or in germ cells (I-L, *Cnot11^GC^*^-/-^). Co-detection of CNOT11 and DAZL or CNOT11 and TUBB3 yields a white signal. The magenta signal is lost from the Sertoli cells in *Cnot11^SC^*^-/-^ testes (E, G) and in the germ cells in *Cnot11^GC^*^-/-^ testes (I, K). The white arrowheads point to Sertoli cells. Nuclei were counterstained with DAPI (gray signal). Scale bar (L): 50 µm.

To test for the physiological role of CNOT11 during spermatogenesis and to bypass early lethality of *Cnot11* knockout (*8*), we inactivated *Cnot11* by crossing mice bearing *Cnot11 lox*P-flanked alleles (*Cnot11^fl/fl^*) with *Amh-Cre* (*19*) or *Stra8-iCre* transgenic mice (*20*). In *Amh-Cre* males, Cre recombinase is expressed in Sertoli cells from embryonic day 13.5, generating thereby a Sertoli cell-restricted knockout from the fetal period (*Cnot11^SC-/-^*). In *Stra8-iCre* males, Cre recombinase is expressed in stem spermatogonia from post-natal day 3 (PND3), generating thereby a germ cell-restricted knockout as early as the first wave of spermatogenesis (*Cnot11^GC-/-^*). We confirmed by IHC the absence of CNOT11 in either Sertoli cells of *Cnot11^SC-/-^* mutants (Fig. 1E-H) or germ cells of *Cnot11^GC-/-^* mutants (Fig. 1I-L).

### Loss of CNOT11 in Sertoli cells leads to oligospermia

*Cnot11^SC-/-^* mutants were infertile (Fig. 2A) and had significantly smaller testes (Fig. 2B). Histological sections showed that adult *Cnot11^SC-/-^* testes displayed vacuolization of their seminiferous epithelium in some tubules and detachment of Sertoli cells from the basal lamina (compare Fig 2E with 2C, arrowhead). In other tubules, the development of germ cells was impaired and syncytia of spermatids were formed (Fig. 2E, arrow). Although some germ cells successfully completed spermatogenesis (Fig. 2E, asterisks), their epididymis contained many malformed spermatozoa and round, dead, cells (Fig. 2F). Numerous mature spermatids remained within the epithelium at stages IX (compare Fig. 2J with 2G, arrowheads) instead of being released into the lumen of the tubule at stage VIII, indicating a failure of spermiation. In agreement with this defect, the shape of the TUNEL-positive cellular debris observed in the seminiferous epithelium of *Cnot11^SC-/-^* males supported an origin from phagocytized spermatids (compare Fig. 2K with 2H, arrowhead). Both failure of spermatid release and subsequent degradation of retained spermatids by Sertoli cells can account for the decrease in the number of epididymal spermatozoa. In addition, using antibodies directed against adipophilin (ADFP), a protein associated with the surface of lipid droplets and used as specific and sensitive marker for lipid accumulation (*21*), we observed that numerous, large lipid droplets accumulated in the cytoplasm of Sertoli cells of *Cnot11^SC-/-^* mutants (compare Fig. 2L with 2I, Fig. S2A-D). Some *Cnot11^SC-/-^* males were severely affected, while others displayed milder defects (not shown). In all cases, the proportion of CNOT11-deprived Sertoli cells per tubule section appeared as in control testes, and all Sertoli cells expressed the transcription factor SOX9 (Fig S2E-H). Interestingly, similar defects (i.e., syncytia of spermatids, vacuoles, retained spermatids, oligospermia, and lipid accumulation) were described in mutant males lacking the CNOT7 catalytic subunit of the CCR4-NOT complex in Sertoli cells (*5*).

**Fig. 2.**
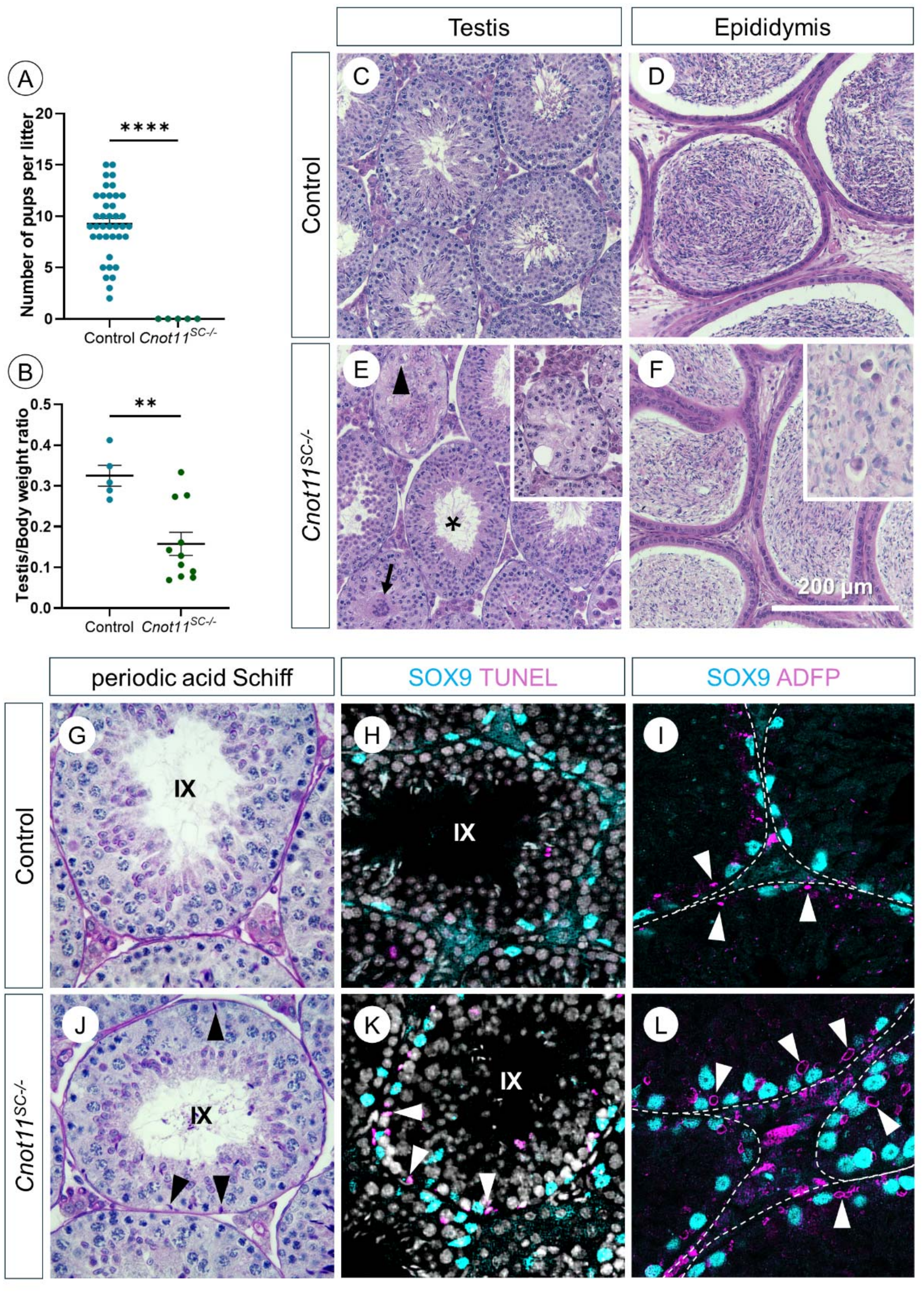
Ablation of CNOT11 in Sertoli cells yields a testicular degeneration at adulthood. (A) Number of pups born from control or *Cnot11^SC^*^-/-^ males mated with wild-type females over 3 months. Two-tailed unpaired Student’s *t*-tests. Mean ± SEM; ****, *p*-value < 0.001. (B) Ratio between testicular and body weights in adult control or *Cnot11^SC^*^-/-^ males. Two-tailed unpaired Student’s t-tests after angular transformation. Mean ± SEM; **, *p*-value < 0.01. (C-F) H&E staining of control (C, D) and *Cnot11^SC^*^-/-^ (E, F) testis (C, E) and epididymis (D, F) sections from adult mice (8-week-old). The insets (E and F) show enlargements of a seminiferous tubule containing a large vacuole (E) and of the cauda epididymis containing malformed spermatozoa and round dead cells (F). The arrow and arrowhead in (E) points to a syncytium of spermatids and a Sertoli cell detached from the basement membrane, respectively. (G, J) PAS staining of histological sections through the testis, illustrating retained mature spermatids at epithelial stage IX in *Cnot11^SC^*^-/-^ males (J). Arrowheads point to retained mature spermatids. (H, K) Detection of SOX9 (cyan signal) and of TUNEL-positive cells (magenta signal) in control (H) and *Cnot11^SC^*^-/-^ (K) testis. Retained, mature, spermatids observed at stage IX of the seminiferous epithelium are TUNEL-positive (arrowheads) when taken up and degraded by Sertoli cells. Nuclei are stained with DAPI (gray signal). (I, L) Detection of SOX9 (cyan signal) and adipophilin (ADFP, magenta signal) in control (I) and *Cnot11^SC^*^-/-^ (L) testis. ADFP forms ring-like figures around lipid droplets (arrowhead), which are much bigger and numerous when CNOT11 is absent from Sertoli cells. Scale bar (in F): 200 µm (A-E), 100 µm (G, H, J, K) and 50 µm (I, L).

### Loss of CNOT11 in spermatogenic cells leads to meiotic arrest at metaphase I

The adult *Cnot11^GC-/-^* were infertile and their testis was smaller (Fig. 3A). Histological analysis revealed that spermatids and spermatozoa were absent from the seminiferous tubules, indicating a meiotic arrest (compare Fig. 3C with 3B). Accordingly, the cauda epididymis was abnormally filled with pycnotic, dead, round cells (Fig. 3D). During the first wave of spermatogenesis, no differences were observed between *Cnot11^GC-/-^* and control testes from PND5 to PND13 (Fig. S3). At PND15-PND17 and at PND19-PND21, the proportions of tubule sections containing pachytene spermatocytes and round spermatids, respectively, were significantly decreased in *Cnot11^GC-/-^* testes (Fig. S4). This decrease is consistent with the meiotic arrest observed in the adult *Cnot11^GC-/-^* testis, and further indicates that progression of meiosis is slightly slowed (by about 2 days) when CNOT11 is lost from the spermatogonia stage. Because of the delayed meiotic progression and the quasi absence of spermatids from PND19 to adulthood, the testis weights of the *Cnot11^GC-/-^* mice were systematically lower than those of the controls (Fig. S5).

**Fig. 3.**
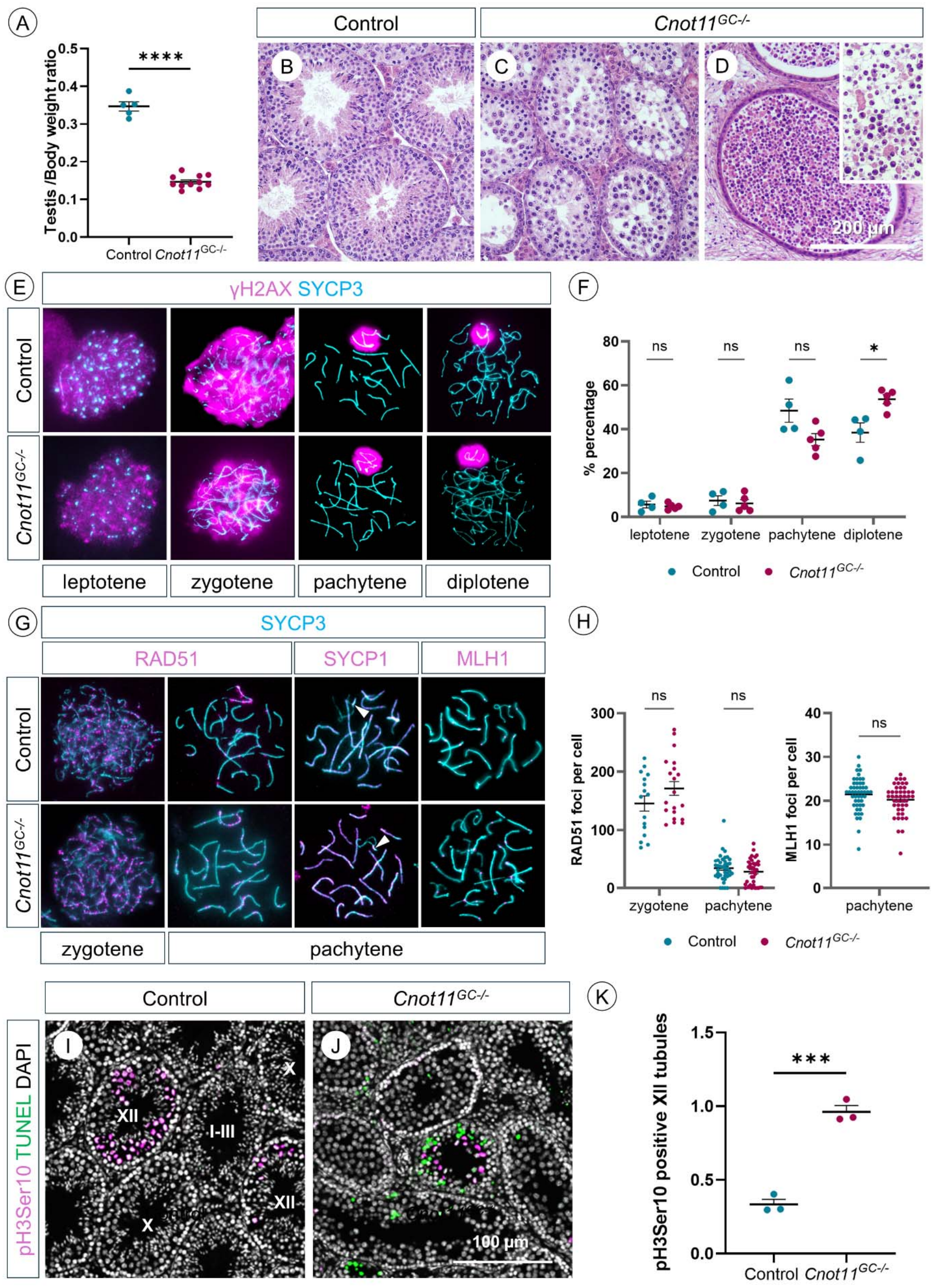
Ablation of CNOT11 in spermatogenic cells impairs the formation of round spermatids without affecting spermatocytes until the diplotene stage. (A) Ratio between testicular and body weights in adult (8-week-old) control or *Cnot11^GC^*^-/-^ males. Two-tailed unpaired Student’s *t*-tests after angular transformation Mean ± SEM; ****, *p*-value < 0.001. (B- D) H&E staining of adult control (B) and *Cnot11^GC^*^-/-^ (C, D) testis (B, C) and epididymis (D) sections. Spermatocytes are the most advanced differentiated germ cell-type observed in *Cnot11^GC^*^-/-^ testis. Spermatids are missing. The inset (in D) shows enlargement of the cauda epididymis containing abundant round dead cells. (E) Detection of γH2AX (magenta signal) and SYCP3 (cyan signal) on surface-spread nuclei of spermatocytes from adult control or *Cnot11^GC^*^-/-^ males to assess the formation of the synaptonemal complex. γH2AX (magenta signal) is detected throughout the nucleus of zygotene spermatocytes, and becomes restricted to the (almost) unsynapsed XY body in pachytene and diplotene spermatocytes. SYCP3 is detected along the axial and lateral elements of the synaptonemal complex. (F) Proportions of spermatocytes observed in control or *Cnot11^GC^*^-/-^ testes at each stage of prophase I. Each dot represents the average of one animal. Two-tailed unpaired Student’s t-tests after angular transformation. Mean ± SEM; *, *p*-value < 0.05 and ns not significative. (G) Detection of SYCP3 (cyan signal) and RAD51, SYCP1 or MLH1 (magenta signals). RAD51 is detected at the double-strand breaks. SYCP1 is detected along the central element of the synaptonemal complex. The overlap of SYCP1 and SYCP3 signals appears white. The white arrowhead points to the paired pseudo-autosomal region of X and Y chromosomes. MLH1 is detected at chiasmata. (H) Number of RAD51 or MLH1 foci detected in zygotene and pachytene spermatocytes of control and *Cnot11^GC^*^-/-^ testis. No differences were detected between control and *Cnot11^GC^*^-/-^ spermatocytes. Each dot represents one cell. Two-tailed unpaired Student’s t-tests after angular transformation. Mean ± SEM; ns, not significative. (I, J) Detection of pH3Ser10 (magenta signal), TUNEL (green signal) and DAPI (gray signal) in control (I) and *Cnot11^GC^*^-/-^ (J) testis. (K) Percentage of tubules simultaneously positive for pH3Ser10 and TUNEL. Two-tailed unpaired Student’s *t*-tests after angular transformation. Mean ± SEM; *, *p*-value < 0.05; ***, *p*-value < 0.01; ****, *p*-value < 0.001. Scale bar (in D): 200 µm (B-D); scale bar (in J): 100 µm (I-J).

Given the arrest of meiosis observed in *Cnot11^GC-/-^* testis, we investigated meiotic progression on chromosome spreads stained for synaptonemal protein complex 3 (SYCP3) and phosphorylated histone H2A.X (γH2AX) (Fig. 3E). We then determined the distribution of spermatocytes at each stage of prophase I. The proportions of leptotene, zygotene and pachytene spermatocytes were similar between control and *Cnot11^GC^*^-/-^ testes. In contrast, the ratio of diplotene spermatocytes was significantly higher in *Cnot11^GC^*^-/-^ mutants (Fig. 3F). Staining chromosome spreads for SYCP1 and SYCP3 showed normal pairing of the autosomes and of the pseudo-autosomal region of the sex chromosomes (Fig. 3G). Then, counting RAD51- and MLH1-positive foci on chromosome spreads indicated normal double-strand break processing and repairing in *Cnot11^GC^*^-/-^ mutants (Fig. 3G, H). Last, we performed TUNEL assays coupled to immunostaining for phosphorylated histone 3 (pH3Ser10) to visualize condensed chromosomes at metaphase stage of prophase I, at stage XII of the seminiferous epithelium cycle (*22*). Numerous TUNEL-positive cells were detected in *Cnot11^GC^*^-/-^ mutants, almost all in stage XII tubules (Fig. 3J, K). In contrast, the rare TUNEL-positive cells detected in control testis were scattered among the 12 stages (Fig. 3I). Collectively, these results indicate that the loss of CNOT11 in spermatogonia and their progenies does not alter spermatocyte differentiation until the diplotene stage. Then, diplotene spermatocytes accumulate and die at metaphase I stage.

### CNOT11 depletion affects key regulators of meiosis metaphase I

To better characterize the arrest observed in metaphase I spermatocytes lacking CNOT11, we investigated the meiotic spindle shape and chromosome alignment by IHC. The spindle and its poles were assessed using antibodies directed against α-tubulin (TUBA) and Nuclear Mitotic Apparatus protein 1 (NUMA1) (*23*), respectively, while the centromeres were localized by using CREST antibodies. In control metaphase I spermatocytes, the centromeres appeared aligned and the spindle was symmetric and the two poles were perpendicular to the equatorial plate, as expected (Fig. 4A). In metaphase I spermatocytes of *Cnot11^GC-/-^* mutants, the spindle was asymmetric, the length of microtubules was variable and the centromeres were scattered, forming an enlarged, irregular equatorial plane (Fig. 4B). In some cases, the spindle was totally disorganized, with randomly positioned poles; the chromosomes were dispersed with no clear attachment to the microtubules (Fig. 4C). In order to assess the length of the spindle, we measured the distance between the two NUMA1-positive poles: its length was significatively longer in germ cells missing CNOT11 (Fig. 4D).

**Fig. 4.**
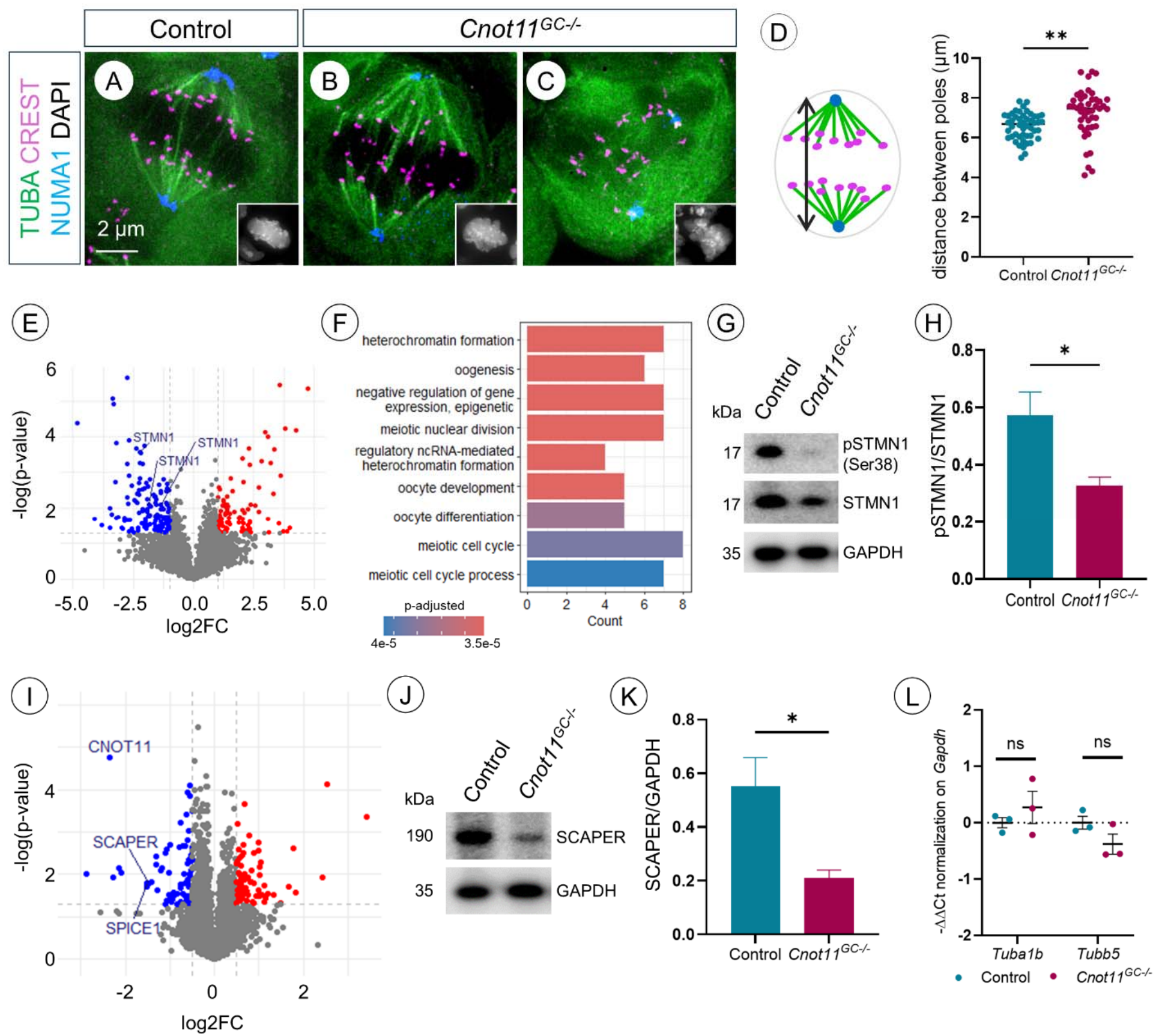
Ablation of CNOT11 affects key regulator of meiotic metaphase I. (A-C) Detection of TUBA (green signal), CREST (magenta signal), NUMA1 (cyan signal), and DAPI (gray signal) on histological sections from adult control (A) and *Cnot11^GC^*^-/-^ (B-C) testes. *Cnot11^GC^*^-/-^ metaphase I cells present mis-aligned chromosomes (B) or completely disorganized spindles (C). (D) Quantification of the distance between spindle poles µm in control and *Cnot11^GC^*^-/-^ metaphase I. Two-tailed unpaired Student’s *t*-tests. Each dot represents one cell. Mean ± SEM; **, *p*-value < 0.01. (E) Volcano plot of the differentially phosphorylated peptides in *Cnot11^GC^*^-/-^ vs control testes (log2FC < -1 or > 1 and *p*-value < 0.05). (F) Gene ontology analysis of the less phosphorylated proteins. (G) Western blot detection of pSTMN1, STMN1 and GAPDH in control and in *Cnot11^GC^*^-/-^ testes. (H) Densitometric analysis in control and *Cnot11^GC^*^-/-^ testis. Two-tailed unpaired Student’s *t*-tests after angular transformation. Mean ± SEM; *, *p*-value < 0.05. (I) Volcano plot of the differentially expressed peptides in *Cnot11^GC^*^-/-^ vs control testes (log2FC < -1 or > 1 and *p*-value < 0.05). (J) Western blot detection of SCAPER and GAPDH in control and in *Cnot11^GC^*^-/-^ testis. (K) Densitometric analysis of western blot bands of control and *Cnot11^GC^*^-/-^ testis. Two-tailed unpaired Student’s t-tests after angular transformation. Mean ± SEM; *, *p*-value < 0.05. (L) Relative mRNA expression of *Tuba1* and *Tubb5* in control and *Cnot11^GC^*^-/-^ testes, analyzed using the 2^−ΔΔCt method and normalized on *Gapdh*.

As protein phosphorylation plays important regulatory roles during metaphase I in spermatocytes (*24*), we profiled the phospho-proteome. Whole protein extracts were prepared at the developmental stage when spermatocytes transitioned to round spermatids, i.e., at PND19-PND20 in controls and at PND21-PND22 in *Cnot11^GC^*^-/-^ mutants taking into account the delay in meiosis progression observed when CNOT11 is absent (see above). We identified 53 peptides (corresponding to 49 proteins) that were less phosphorylated, and 33 peptides (corresponding to 26 proteins) that were more phosphorylated in *Cnot11^GC-/-^* testes (Fig. 4E, Suppl. Table 1). Using clusterProfiler (*25*), we performed gene ontology (GO) terms analysis. The less phosphorylated proteins were associated to meiosis, cell-cycle, oogenesis and heterochromatin (Fig. 4F), while the more phosphorylated proteins were not related to spermatogenesis or cell division (data not shown). Among the proteins displaying decreased phosphorylation was Stathmin1 (STMN1), a key regulator of mitotic spindle formation (*26*). Using western blot, we confirmed the decreased phosphorylation of STMN1 on Ser38 in *Cnot11^GC-/-^* testes (Fig. 4G-H). Taken together our results showed that the depletion of CNOT11 in spermatogenic cells causes the faulty arrangement of the meiotic spindle and is correlated with decreased phosphorylation of STMN1.

Then to identify other potential deregulated proteins, we prepared whole testis protein extracts from control at PND19-PND20 and *Cnot11^GC^*^-/-^ males at PND21-PND22, and performed mass-spectrometry analyses. After data processing and quality controls, 14 proteins were identified that were less abundant in *Cnot11^GC-/-^* testes, and 17 proteins that were more abundant (Suppl. Table 2). Among the most less abundant proteins there was CNOT11, validating thereby our experiment, but also SPICE1 and SCAPER (Fig. 4I). SPICE1 is a microtubule-interacting protein involved in mitotic spindle assembly and metaphase chromosome alignment (*27*). SCAPER is a partner of CNOT11, involved in the translation-coupled regulation of *Tuba1b* and *Tubb5* tubulin mRNAs stability by the CCR4-NOT complex, playing thereby a role during organization of the mitotic spindle and chromosome segregation (*14*, *28*). We validated the decrease of SCAPER protein level in *Cnot11^GC-/-^* testes by western blot (Fig. 4J-K). However, we did not observe any differences of *Tubb5* and *Tuba1b* mRNA steady state levels between mutant and controls by RT-qPCR analyses (Fig. 4L). Our finding thus indicates that SCAPER/CNOT11 does not regulate tubulin mRNA levels during meiosis, as it does during mitosis.

### Single-cell RNA-seq experiments confirmed CNOT11-deprived spermatocytes are arrested at the metaphase I stage of meiosis

To assess more comprehensively the impact of CNOT11 ablation on gene expression and germ cell progression through meiosis and spermatogenesis, we performed probe-based single-cell RNA sequencing (scRNA-seq) targeting the whole transcriptome. Testicular cell suspensions were prepared from PND19-PND20 controls and PND21-PND22 *Cnot11^GC-/-^* testes. After data processing and quality controls, we assembled an atlas composed of 10,696 control and 9,801 mutant testicular cells, originating from biological triplicates. The 20,497 cells were partitioned into 14 clusters (named C1 to C14) when projected into a two-dimensional space (Fig. 5A). Then, known gene markers described in published datasets were used to identify clusters made of spermatogonia, spermatocytes at leptotene, zygotene, early and late pachytene, diplotene-metaphase I stages, round spermatids, Sertoli, *rete* testis, Leydig, interstitial, endothelial, and peritubular myoid cells, as well as macrophages (Fig. 5B, Suppl. Table 3). The spermatogenic cell clusters organized in an ordered, consecutive arrangement from spermatogonia (C1) to round spermatids (C7), reflecting the chronological progression of cell differentiation (Fig. S6). The clusters from control and *Cnot11^GC-/-^* testes perfectly overlapped and contained similar proportions of cells, except for the diplotene-metaphase I spermatocyte and round spermatid clusters (C6 and C7, Fig. 5A). Almost 85% of the cells in C7 belonged to the control testis (Suppl. Table 3). The 126 spermatids identified in *Cnot11^GC-/-^* testes likely originated from spermatocytes in which excision of *Cnot11 lox*-P-flanked alleles by Cre was inefficient, a situation occurring in about 2% of tubules with *Stra8-iCre* transgene and already described (*29*). Alternatively, they may result from a bypass of the metaphase I checkpoint. Whatever their origin, these results fit well with the morphological analysis, confirming that progression of meiosis proceeds until metaphase I, but then stops when CNOT11 is lacking.

**Fig. 5.**
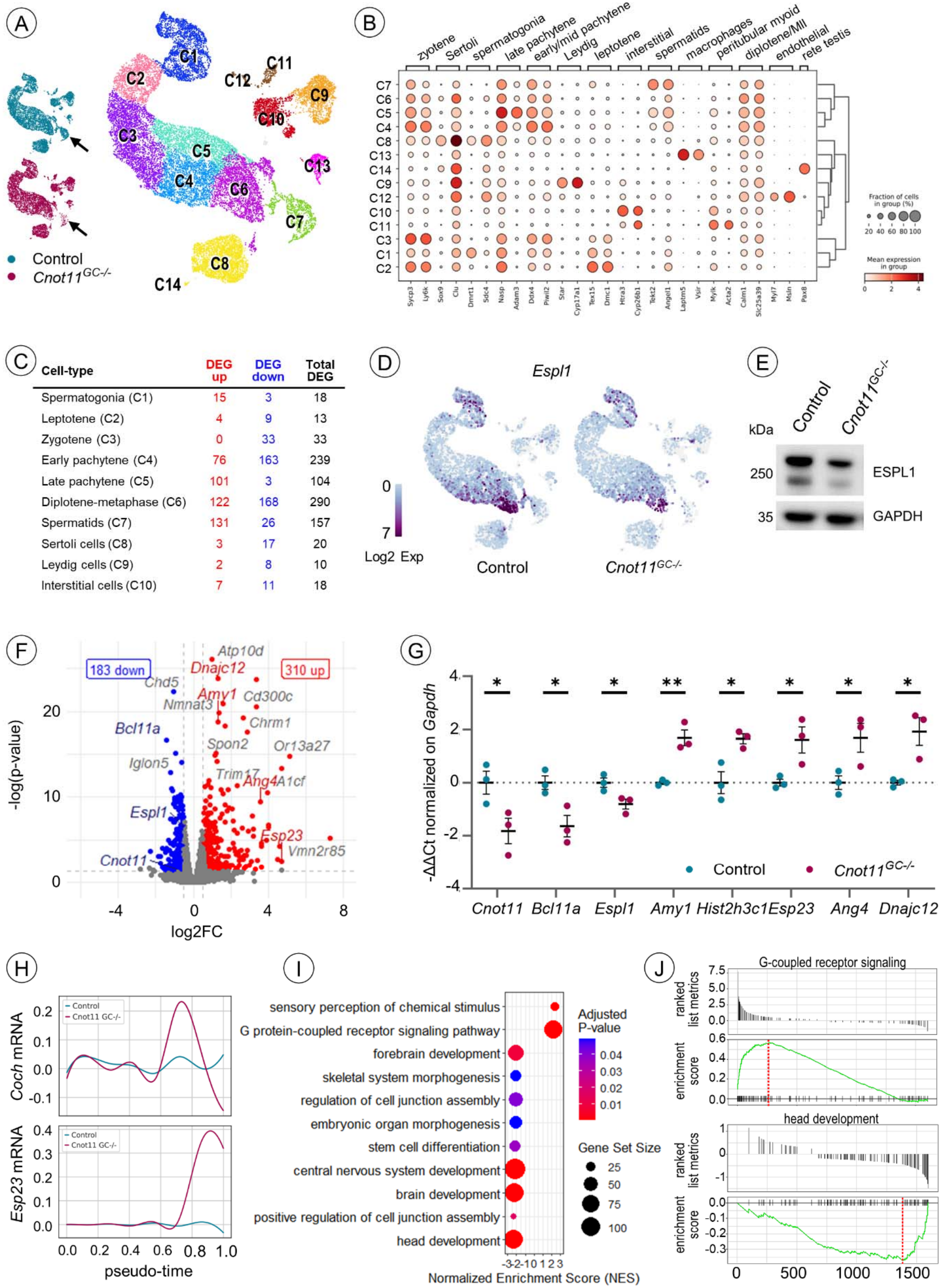
Transcriptomes of control and *Cnot11^GC^*^-/-^ testicular cells at a single-cell resolution. (A) Uniform manifold approximation and projection (UMAP) plot of single-cell transcriptomes from control and *Cnot11^GC^*^-/-^ testes at PND19-PND20 and PND21-PND22, respectively, partitioned into 13 coloured cell clusters (named C1-C13) using Seurat graph-based clustering. The inset on the left side shows UMAP plots of the transcriptome from control (blue) and *Cnot11^GC^*^-/-^ (pink) testes. The arrows point to the spermatid clusters (C7). (B) Dot plots representing the predicted association of cell clusters from the control and *Cnot11^GC^*^-/-^ single-cell dataset (x-axes) to cell types (y-axes). The dot size represents the fraction of cells in the group (ranging from 20% to 100%) and the colour intensity indicates the mean expression in the group (from white to dark red). (C) Results of the differentially expressed genes (DEG; log2FC < -0.4 or > 0.4; FDR < 0.05) analysis in *Cnot11^GC^*^-/-^ vs control testicular cells. (D) *Espl1* expression projected on the single-cell RNA-seq UMAP of control and *Cnot11^GC^*^-/-^ testicular cells. The colour intensity (from light blue to violet) indicates the log2 expression (ranging from 2 to 12). (E) Western blot detection of ESPL1 and GAPDH in control and in *Cnot11^GC^*^-/-^ testes. (F) Volcano plot of the differentially expressed protein coding genes in *Cnot11^GC^*^-/-^ vs control testes in the poly(A)- RNA-seq experiment (log2FC < -0.5 or > 0.5 and *p*-value < 0.05). (G) Relative mRNA expression of the indicated genes in control and *Cnot11^GC^*^-/-^ testes, analyzed using the 2^−ΔΔCt method and normalized on *Gapdh*. Each dot represents one sample. Two-tailed unpaired Student’s *t*-tests. Mean ± SEM; *, *p*-value < 0.05; **, *p*-value < 0.001. (H) Fitted plot of scaled expression along pseudo-time of *Coch* and *Esp23* in control and *Cnot11^GC^*^-/-^ spermatocytes. The 0 and 1 on pseudo-time scale refer to spermatogonia and spermatids, respectively. *Coch*, cochlin (controls cell shape and motility in the trabecular meshwork); *Esp23*, exocrine gland secreted peptide 23 (elicits electrical response in the vomeronasal epithelium). (I) Gene set enrichment analysis (GSEA) of analyses of the poly(A)-RNA-seq data from control and *Cnot11^GC^*^-/-^ testis. The dot size represents the gene set size (ranging from 25 to 100) and the colour intensity indicates adjusted *p*-value (from blue to red). (J) Example of GSEA plots obtained for two selected biological process: G-coupled receptor signaling and head development.

Analysis of differentially-expressed genes (DEG) revealed minor changes in spermatogonia, leptotene spermatocytes, and somatic cells. In zygotene spermatocytes about 30 genes were significantly deregulated, out of which *Cnot11* was down, as expected. The most important changes were found in spermatocytes at early, late pachytene and diplotene stages, as well as in spermatids (Fig. 5C, Suppl. Table 4). It is worth noting that the number of upregulated genes were more abundant in late spermatocytes, which was expected in case CNOT11 was involved in mRNA degradation (Fig. 5C). Among the downregulated genes was *Ccna1* (Fig. S6B), the KO of which induces arrest of meiosis at the metaphase I stage (*30*). We found a slight, but not significant, decrease of CCNA1 protein level in the testis of PND22 *Cnot11^GC^*^-/-^ mice by western blot (Fig. S6C). The expression of Separase (*Espl1*), which triggers metaphase to anaphase transition by hydrolyzing cohesin (*31*), was also downregulated (Fig. 5D). We validated its decrease by RT-qPCR (Fig. 5G) and by western blot (Fig. 5E). The expression of several genes involved in spindle formation and/or chromosome alignment was slightly but not significantly decreased (e.g., *Kif11*, *Cenpe* and *Dhx8*). It is worth noting that *Tuba1* and *Tubb5* mRNA levels expression were not changed (Fig. S6D), in agreement with our RT-qPCR analysis presented above. Functional analysis of the DEGs highlighted GO terms such as “cytoskeleton”, “dynein/ microtubule-based movement” in late pachytene spermatocytes, and “spermatogenesis” in spermatids (Suppl. Table 5), which was poorly informative on the role of CNOT11, aside from metaphase I progression. Together, these results show that CNOT11 ablation predominantly alters gene expression in late meiotic spermatocytes, with a preferential accumulation of transcripts and reduced expression of key regulators of the metaphase I-to-anaphase I transition, consistent with the observed meiotic arrest.

### Ablation of CNOT11 in spermatogenic cells increases the steady-state level of coding genes unrelated to spermatogenesis and of numerous lncRNA

The method we used for the scRNA-seq experiment was limited to probe-targeted mRNAs. To further assess RNA alterations, we performed poly(A)-RNA-seq using total RNA extracted from whole testes of controls at PND15 and *Cnot11^GC-/-^* mutants at PND17, when most of the tubules contained early to mid-pachytene spermatocytes (Fig. S4A, D). After data processing and quality controls, we analyzed the DEGs (Suppl. Table 6). As described in other CCR4-NOT subunits loss-of-function studies, in *Cnot11^GC^*^-/-^ testes the number of upregulated DEG was much larger than that of downregulated DEG. As to protein coding genes, 310 were up while 183 were down (Fig. 5F). We confirmed by RT-qPCR deregulation of 7 coding genes (Fig. 5G), including *Cnot11* whose expression was reduced in *Cnot11^GC^*^-/-^ testes, as expected. Among the upregulated genes, several of them were ectopically expressed (e.g., *Amy1*, *Ang4*, *Chrm1*, *Coch*, *Dnajc12*, *Esp23*, *Hist2h3c1*, *Hoxd13*, *Spon2*). A pseudo-time analysis of gene expression was then performed on scRNA-seq data using spermatogonia and spermatid clusters as starting and ending points, respectively (Fig. S7). The obtained dynamic plots confirmed that expression of all these genes was increased in *Cnot11^GC^*^-/-^ at the late stage of meiosis, while they were not expressed in control testes (Fig. 5H; Fig. S8).

Then, we performed gene set enrichment analyses (GSEA), ranking the DEG in poly(A)-RNA-seq based on their fold-change values. Significative enrichments were detected for biological processes such as sensory perception of chemical stimulus, G-protein coupled receptor signaling pathway, forebrain and head development, among others, all of which were totally unrelated to meiosis or cell-division (Fig. 5I, J; Suppl. Table 7). This result combined with the plots for the dynamic expression of DEG in scRNA-seq indicates that absence of CNOT11 in spermatogenic cells induces the ectopic or deregulated expression of many genes that are normally not involved in spermatogenesis.

As to long non-coding transcripts (lncRNAs), 45 and 623 were down and up regulated, respectively (Fig. 6A). We confirmed by RT-qPCR deregulation of 2 lncRNAs (Fig. 6B). Of the 623 upregulated lncRNAs, 153 and 215 were found as robustly expressed in datasets available for PND15 testes and pachytene spermatocytes, respectively (Fig. 6C). They corresponded to “genuine” testicular lncRNA, 122 of them were expressed in the 2 datasets (Fig. 6D, upper panel). On the opposite, 146 and 171 upregulated lncRNA in *Cnot11^GC^*^-/-^ testes were found as not, or lowly, expressed in PND15 testes and pachytene spermatocytes, respectively (Fig. 6C). They corresponded to lncRNA normally not present in testis, 103 of them were common to the 2 datasets (Fig. 6D, lower panel). Thus, following the example of coding genes, a significant proportion of upregulated lncRNAs in *Cnot11^GC^*^-/-^ testes (about 25%) corresponded to “ectopically” expressed lncRNAs. Together, these results show that CNOT11 ablation leads to the widespread accumulation of both protein-coding and long non-coding ectopic transcripts, highlighting a role for CNOT11 in maintaining transcriptome integrity during spermatogenesis.

**Fig. 6.**
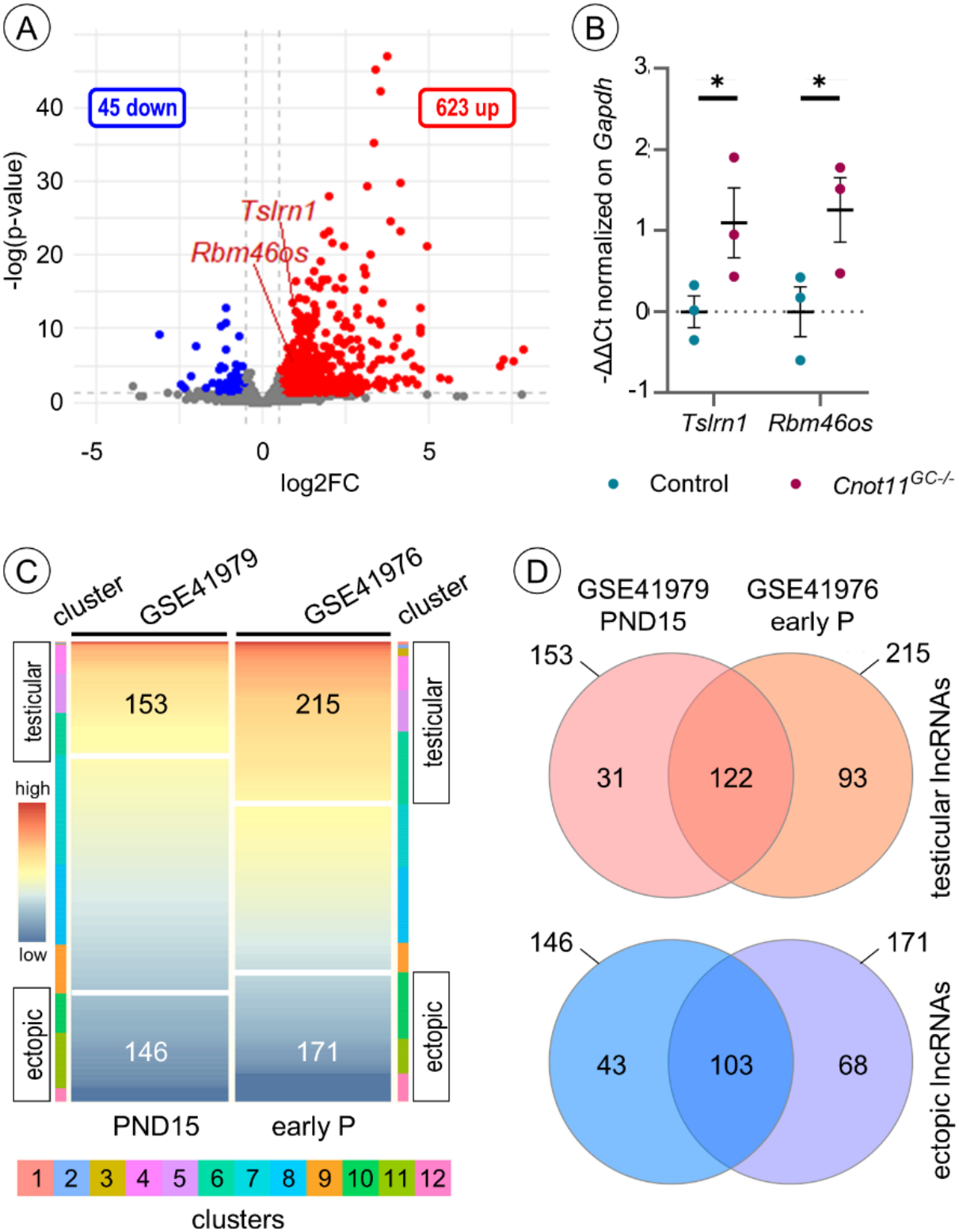
Ablation of CNOT11 upregulates a great quantity of lncRNAs. (A) Volcano plot of the differentially expressed lncRNAs in *Cnot11^GC^*^-/-^ vs control testes (log2FC < -0.5 or > 0.5 and *p*-value < 0.05). (B) Relative mRNA level of *Tsrln1* and *Rbm46os* in control and *Cnot11^GC^*^-/-^ testes, analyzed using the 2^ΔΔCt method and normalized on *Gapdh*. (C) Heatmap showing the expression of the 623 lncRNAs upregulated in *Cnot11^GC^*^-/-^ testes in GSE41979 and GSE41976 datasets for PND15 testes and FACS-purified adult early pachytene spermatocytes, respectively. Red to blue signals show lncRNA expression in the 2 datasets. Clusters #1 to #6 contain lncRNA robustly expressed, corresponding to “testicular” lncRNA. Clusters #10 to #12 contain lncRNA lowly/not expressed, corresponding to “ectopic” lncRNAs. (D) Venn diagrams showing the overlap between the 153 and 215 so-called “testicular” lncRNAs (upper panel) or between the 146 and 171 lncRNA so-called “ectopic” lncRNAs (lower panel) that are upregulated in *Cnot11^GC^*^-/-^ testes.

## DISCUSSION

The CCR4-NOT complex is the main cytoplasmic deadenylation machinery (*1*). In this study, we investigated the role of its non-catalytic subunit CNOT11 *in vivo* known to interact, via its C-terminal domain, with proteins (e.g., GGNBP2 and SCAPER) to tether the CCR4-NOT complex to specific RNAs and to promote their degradation (*9, 14, 28*). We investigated the role of CNOT11 in Sertoli cells and germ cells using a cell-type restricted ablation approach to overcome the lethality of *Cnot11^-/-^* embryos (*8*).

On the one hand, we generated mice lacking CNOT11 in Sertoli cells starting from E13.5 (*Cnot11^SC-/-^* mutants). At this stage and until PND8, Sertoli cells proliferate (*32*). However, the seminiferous tubules of adult *Cnot11^SC-/-^* mice show no alteration in the number of Sertoli cells, indicating that CNOT11 is dispensable for Sertoli cell mitotic division. Nonetheless, *Cnot11^SC-/-^* mice are infertile because their seminiferous tubules display lipid accumulation, syncytia of spermatids, spermatids retention and vacuolization. Some severely affected tubules display Sertoli cells only. Remarkably, similar abnormalities of the seminiferous tubules are observed in *Cnot7^-/-^* mutants (*5*), or in mice lacking RXRB in Sertoli cells (*Rxrb^SC-/-^* mutants) (*33, 34*). Since spermatogonia stem cells purified from *Cnot7^-/-^* mutants and transplanted into *Kit^W/W-v^* mutants are able to undergo spermatogenesis, it is proposed that CNOT7 is instrumental in Sertoli, but not in germ cells (*5*). The similarity between *Cnot7^-/-^*, *Rxrb^SC-/-^* and *Cnot11^SC-/-^* phenotypes may indicate they all act on the same pathways. Rather unexpectedly, CNOT7 is shown to interact with nuclear RXRB, enhancing its transcriptional activity (*5*). Other subunits of the CCR4-NOT complex can also act in the nucleus to alter transcription. For instance, CNOT1 interacts with RXR to alter transcription mediated by RXR-containing heterodimers (*35*). In this context it is conceivable that proper transcription by RXRB in Sertoli cells may depend upon a complete CCR4-NOT complex, the assembly (or function) of which may be altered by the deletion of CNOT11 or CNOT7. In the Sertoli cell nucleus, RXRB dimerizes with the oxysterol receptor (LXRB) to promote transcription of the membrane transporter *Abca1*, favoring cholesterol efflux from Sertoli cells and preventing thereby lipid accumulation (*21*). Thus, the CCR4-NOT complex and nuclear RXRΒ may interact together to control the transcription of shared targets (e.g., *Abca1*). This would constitute an unexpected role of the CNOT11-containing CCR4-NOT complex, independently of mRNA deadenylation.

On the other hand, we generated mice lacking CNOT11 in stem spermatogonia from PND3 (*Cnot11^GC-/-^* mutants). As CNOT11 ablation has no noticeable impact on the histology of the seminiferous epithelium prior to PND15, we assume that spermatogonia proliferation (mitotic cell division) and differentiation, as well as meiotic initiation do not require CNOT11. This stands in marked contrast to the deletion of CNOT3 in spermatogonia at PND3 or in the adult, which results in impaired stem spermatogonia proliferation and differentiation (*4*). Although their premeiotic cells are unaffected, the *Cnot11^GC-/-^* mutants are infertile. First, meiosis is slowed down by about two days from PND15, pointing to a role for CNOT11 in meiotic progression. Then, spermatocytes arrest differentiation at metaphase I and die. They display, however, no detectable defects during prophase I progression: homologous chromosome pairing, DSBs repair and crossing over all occur normally despite the absence of CNOT11. Again, this contrasts with the loss of CNOT4, which heavily affects pachytene spermatocytes: their XY chromosomes do not pair and DSBs are not properly repaired. These spermatocytes fail to clear transcripts related to cell cycle, meiotic cell division and spermatogenesis, because of impaired deadenylation of mRNAs between the zygotene and pachytene stages of meiosis (*6*). Finally, contrary to CNOT11 loss-of-function, CNOT6L knockout has no obvious effect on spermatogenesis (*6*). Taken together, the loss of CNOT11 in spermatogonia and their progenies does not induce defects similar to those displayed by mutants lacking other subunits of the CCR4-NOT complex, suggesting CNOT11 has a specific and yet undescribed function in the testis.

We show that expression of SCAPER is decreased in *Cnot11^GC-/-^* testes. SCAPER, known to interact with CNOT11 (*14*), engages the CCR4-NOT deadenylating complex to trigger tubulin *Tuba1b* and *Tubb* mRNA decay, allowing thereby efficient progression of the mitotic cell-cycle both *in vitro*, in cultured cells (*14*, *28*) and *in vivo*, in mouse and human spermatogonia (*16*, *17*). Yet, we show here that the level of mRNAs coding the TUBA1B and TUBB mouse orthologs, i.e., *Tuba1b* and *Tubb5*, is not changed in *Cnot11^GC-/-^* testes. Accordingly, mitotic cell-division is not altered in the absence of CNOT11 because no defects are observed prior to the pachytene stage of spermatogenesis in *Cnot11^GC-/-^* testes. Together this suggests that CNOT11 does not act in meiotic cells as it does in mitotic cells, through interacting with SCAPER. Interestingly, SCAPER is also known as a regulator of the G2/M transition (*36*), and loss-of-function mutation of the SCAPER ortholog in *Drosophila melanogaster* induces defects of meiotic spindle formation (*17*). Thus, the decrease of SCAPER amount may explain, at least in part, the metaphase I defects observed in CNOT11-deficient spermatocytes. During the G2/M transition, SCAPER acts by anchoring CCNA1 in the cytoplasm (*36*). In spermatocytes, CCNA1 is shown as required for the transition from diplotene to metaphase I (*30*). Thus, a decreased amount or a miss localization of CCNA1 may explain the metaphase I defects. We found a lower expression of CCNA1 in *Cnot11^GC-/-^* testis, although the difference with control testes is not significant, but we were unable to assess CCNA1 localization using IHC experiments.

Meiosis and metaphase I require the coordinated action of several proteins, some of which are activated by phosphorylation. We found that STMN1 and ESPL1 (separase) are less phosphorylated in *Cnot11^GC-/-^* testis, and that both *Espl1* mRNA and ESPL1 protein levels are also decreased. Phosphorylation of STMN1 by cyclin-dependent kinases inhibits its microtubule-destabilizing activity, thereby enabling proper spindle assembly (*37*, *38*). ESPL1 promotes the hydrolyzation of the cohesins and the separation of the chromosomes. Its phosphorylation allows timely activation of separase at anaphase (*39*). Cells expressing a non-phosphorylated form of ESPL1 present misalignment and premature segregation of chromosomes (*40*). It is therefore possible that the decreased phosphorylation of STMN1 and ESPL1 is linked to the asymmetry in the kinetochore microtubules and to the misaligned chromosomes observed in metaphase I spermatocytes lacking CNOT11. Additionally, we also observe in *Cnot11^GC-/-^* testis a decreased expression of SPICE1 that is normally required for correct chromosome alignment during mitosis (*27*). Together, these combined defects could explain the metaphase I arrest observed in CNOT11 deficient spermatocytes.

At the molecular level, scRNA-seq and poly(A)-RNA-seq indicated that the levels of mRNA coding for several proteins involved in spindle formation and chromosome alignment are decreased, although moderately. This is, for instance, the case of kinesin family member 11 (*Kif11*), centromere-associated protein-E (*Cenpe*) and DEAH-box helicase 8 (*Dhx8*) (*41*–*43*). It is possible that these modest reductions in gene expression collectively and synergistically impair the completion of metaphase I, thereby contributing to the spermatogenic defects observed in *Cnot11*^GC-/-^ mice. Aside those small decreases, we also found that the expression of more than 300 coding genes is significantly upregulated in *Cnot11^GC-/-^* testis. This is in agreement with the higher number of upregulated than downregulated genes, as observed when other subunits of the CCR4-NOT complex are deleted *in vivo*, as for instance CNOT3 and CNOT1 in the liver (*44*, *45*). GSEA analysis indicated that the upregulated genes are not enriched for spermatogenesis-, meiosis-, cell division-related gene ontology terms, surprisingly. Moreover, several of them correspond to genes ectopically expressed in germ cells [e.g., APOBEC1 complementation factor (*A1cf*), muscarinic cholinergic receptor 1 (*Chrm1*)]. As to lncRNAs, we observed that 14 times more of them are upregulated when compared to the downregulated ones. Some of these lncRNA are required for proper meiosis or expression of centrosome/microtubule genes (e.g., *Aym1*, *4930463O16Rik*) (*46*, *47*). Some other are specifically expressed during spermatogenesis and are well conserved among mouse and rat (*Tslrn1*, *Rbm46os*, *Gm50166*, *4933440M02Rik*) (*48*). However, near one fourth of the upregulated lncRNAs in *Cnot11^GC-/-^* testis are absent from datasets describing testicular or spermatocytes lncRNAs (*49*). Indeed, during spermatogenesis ∼18,700 genes are expressed, producing background transcriptional noise (*50*). We therefore hypothesize that the CCR4-NOT complex may play, through its CNOT11 subunit, a role in reducing this noise by clearing useless transcripts. The mechanism by which it does so is yet unknown, but impairing it yields arrest of meiosis at the end of prophase. We could speculate that CNOT11 interacts with SCAPER to target the degradation of specific transcripts other than those coding for tubulins. Alternatively, CNOT11 could interact with other, yet unknown, testicular RNA-binding protein(s) to drive deadenylation of targeted mRNAs, notably those that are useless to spermatogenesis.

### Limitations of the study

Our study demonstrates that CNOT11 is required for the proper completion of male meiosis I. However, it is important to highlight that some of the findings presented herein are observational in nature and warrant functional studies to evaluate further. Additionally, future studies are necessary to explore the phenotype induced by CNOT11 loss-of-function in humans. Further analyses are also necessary to investigate whether CNOT11 contributes to targeted mRNA and/or lncRNA degradation, guided by yet unknown testis-specific partners.

## MATERIALS AND METHODS

### Mouse strains, genotyping and tissue collection

Mice bearing *loxP*-flanked alleles of *Cnot11* (*Cnot11*^fl/fl^) were purchased from GemPharmatech company (strain C57BL/6JGpt-*Cnot11^em1Cflox^*/Gpt; #T015074). The *loxP* sites are located upstream of exon 3 and downstream of exon 5, leading to a frameshift in the open reading frame when deleted. The *Cnot11*^fl/fl^ mice were crossed with mice bearing the *Plekha5*^Tg(AMH-cre)1Flor^ transgene (*19*), or with mice bearing the Tg(*Stra8*-icre)1Reb transgene (*20*). The resulting genetic background was a mixed of C57BL/6 (50%) and 129/SvPass (50%). They were fed at libitum and housed in licensed animal facilities (agreements D67-218-40 and D67-218-37) in a temperature- and light-controlled room. All experiments were approved by the local ethical committee (Com’Eth, APAFIS #39887-2022120214179902 v4), and were supervised by N.B.G. and N.V., who are qualified in compliance with the European Community guidelines for laboratory animal care and use (2010/63/UE). Testes were collected from PND5 to PND22 prepubertal animals, and from 8-week-old adult mice.

### Histology and immunohistochemistry

For histology, testis samples were fixed in Bouin’s fluid for 16 hours, dehydrated, embedded in paraffin and cut in 5 µm-thick sections. The sections were stained with hematoxylin and eosin, periodic acid Schiff (PAS), osmium tetroxide, toluidine blue or oil red O according to standard procedures. Stained slides were scanned using the Axioscan 7 (Zeiss) and representative images were captured using a brightfield microscope (DM-LA, Leica).

For immunohistochemistry (IHC), testes were fixed by intracardiac perfusion of ice-cold 4% (w/v) paraformaldehyde in phosphate buffered saline (PBS), then kept in the same fixative overnight at 4°C. Subsequently, the testes were dehydrated, embedded in paraffin and cut in 5 µm-thick sections. Sections were deparaffinized and rehydrated. The antigens were retrieved for 20 minutes in a pressure cooker either in 10 mM sodium citrate buffer at pH 6.0 or in Tris-EDTA at pH 9.0 (10 mM Tris Base, 1 mM EDTA, 0.05% (v/v) Tween 20). The sections were then incubated with the primary antibodies diluted in PBS containing 0.1% (v/v) Tween 20 (PBST) for 16 hours at 4°C in a humidified chamber. After rinsing three times for 3 minutes in PBST, the sections were incubated with the secondary antibodies and 4’,6-diamidino-2-phenyl-indole (DAPI) (Roche Diagnostics, Meylan, France) for 1 hour at room temperature in a humidified chamber. The sections were rinsed three times and mounted (Vectashield; Vector Laboratories). TUNEL staining was performed using the In Situ Cell Death Detection Kit, Fluorescein (Roche, Mannheim, Germany), according to the manufacturer’s instructions. The antibodies are listed in Suppl. Table 8. Images were captured using a widefield fluorescence microscope (DM-LA, Leica or AxioImager M2 with Apotome module, Zeiss) or, for metaphase I images, Nikon Ti2 Eclipse microscope equipped with a Yokogawa CSU-X1confocal spinning disk and a live-SR module (Gataca systems) driven by Metamorph Software.

### Immunostaining of surface spread spermatocytes

Snap-frozen adult testis samples were used to prepare surface spread spermatogenic cells. Briefly, approximately 5 mg of frozen testicular tissue was thawed and macerated in 0.2 ml DMEM/F-12 medium (#31331, Thermo Fischer Scientific) to produce a cell suspension. Two drops of cell suspension were let fall on a Superfrost microscope slide (Ephredia), mixed with two drops of 0.05% (v/v) Triton X-100 solution for 10 minutes, after which seven drops of fixative solution [2% (w/v) paraformaldehyde, 0.02% (v/v) Triton X-100 in PBS] were added for 30 minutes at RT. The slides were briefly dipped in distilled water and air-dried. Following rehydration in PBS, the slides were immersed in PBST containing 0.15% (w/v) BSA for 1 hour at RT. The slides were incubated with primary and secondary antibodies (Suppl. Table 8) as described for the immunohistochemistry. Images were captured using a widefield fluorescence microscope with 100x objective in oil (DM-LA, Leica).

### Cell preparation for scRNA-seq

The single cell (sc) suspensions were prepared with the Chromium Next GEM Single Cell Fixed RNA Sample preparation kit (10x Genomics Leiden, The Netherlands) according to the manufacturer’s instructions (CG00053 -Rev B). Briefly, snap frozen testes were minced on a glass cold petri dish. The tissue was fixed in 1ml of fixation buffer at 4° for 17 hours, centrifuged at 850 g for 5 minutes at RT and washed two times in PBS. The pellet was resuspended in the Quenching Buffer, centrifuged at 850 g for 5 minutes at RT and resuspended in a Miltenyi C tube (Miltenyi Biotec) with warm dissociation solution. The tissue pellet was dissociated in a gentleMACS™ Dissociator (Miltenyi Biotec) with the following program: temp ON; spin 50 rpm, 20 seconds; spin 1,000 rpm, 30 seconds; spin -1,000 rpm, 30 seconds; end. The cells were passed in a 30 µm filter and centrifuged at 850g for 5 min at RT.

### Library preparation, sequencing and bioinformatic analysis for single scRNA-Seq

Single cell libraries were generated using the Chromium Next GEM Single Cell Fixed RNA reagent set (10x Genomics), according to the manufacturer’s instructions. During this process, cell counting was performed using an ADAM MC Plus Fluorescence cell counter (NanoEntek, Seoul, Korea) with a mixed solution of acridine orange and DAPI. For each of the 6 samples, from 1,070,000 to 1,990,000 cells were hybridized with a unique Mouse WTA Probe Barcode (10x Genomics, PN-1000492). Hybridizations were completed in 80 µL of hybridization mixture plus 20 µL of whole transcriptome atlas (WTA) probes at 42°C for 21 h. Following cell re-counting, an equal number of cells from each reaction was combined in a single pool before washing. Cells were then loaded onto the Chromium iX using a Next GEM Chip Q, targeting 5,000 cells per reaction for a total of 64,000 cells loaded per library (6-plex). Full-length cDNA amplification was completed using 8 cycles of PCR. Dual-index library construction was performed with 10 cycles during sample index PCR. Final library quantification and quality controls were performed using the Bioanalyzer 2100 (Agilent Technologies, Les Ulis, France). Libraries were sequenced on an Illumina NextSeq 2000 sequencer as paired-end 28 + 85 base reads. Image analysis and base calling were performed using RTA version 2.7.7 and BCL Convert version 3.8.4. The reads were processed using the Cell Ranger Multi-pipeline (version 8.0.1, 10x Genomics) with the refdata-gex-mm10-2020-A reference transcriptome and the Chromium_Mouse_Transcriptome_Probe_Set_v1.0.1_mm10-2020-A probe set provided by 10x Genomics. This workflow was used for gene quantification and sample demultiplexing.

### Bioinformatic analysis of scRNA-seq

Demultiplexed raw sequencing data were processed using STARsolo, a subpackage of the STAR RNA-seq read mapper (v2.7.10b) adapted for single-cell UMI-based sequencing protocols (*51*). Reads were mapped to the mouse reference genome GRCm38. The cell-count matrices and corresponding gene and barcode tables were used as the final output for downstream processing. Matrices from both genotypes were integrated into a single AnnData object using anndata (*52*) and processed simultaneously with the SCANPY scRNA-seq toolkit (*53*) following a standard pipeline. After integration, the scRNA-seq dataset was filtered according to the following criteria: (1) a minimum total read count of 1,500 per cell, (2) a maximum total read count of 40,000 per cell, (3) a mitochondrial gene fraction below 20% per cell, (4) a minimum of 1,000 genes expressed per cell, and (5) gene occurrence in at least 20 cells. Following filtering, 23,368 cells and 16,380 genes were retained for further analyses. Data were normalized by size factors using the SCANPY function. To reduce data dimensionality and construct single-cell maps, the UMAP algorithm was applied to the normalized count matrix using default settings. Before UMAP calculation, principal-component analysis was performed, followed by neighborhood graph construction. Doublets were identified and removed separately for each genotype using Scrublet (*54*). Ambient RNA contamination was detected and reduced using scAR (*55*). Following denoising, the procedure described above was repeated using the denoised raw counts. The denoised UMAP was clustered using the Leiden algorithm with a resolution of 0.2. Leiden clusters were subsequently annotated using marker-gene sets. Differential gene expression (DGE) analysis was performed using DESeq2 analysis treating pseudo-bulk samples generated by aggregating counts for each biological sample and cell-type. This approach has proven benchmarked superiority for scRNA-seq (*56*). For pseudo-time inference, cells of each lineage of interest were first restricted to the relevant developmental trajectory on the basis of prior annotation. A root cluster was defined from the earliest annotated cell state. The centroid of the root cluster was calculated in the selected low-dimensional representation, and the observed cell nearest to this centroid was used as the root cell. A k-nearest neighbor graph was then constructed in the chosen latent space, followed by diffusion map embedding and diffusion pseudo-time (DPT) estimation. To characterize expression dynamics along pseudo-time, genes were filtered to retain only sufficiently expressed features. Continuous gene expression curves were generated across pseudo-time while preserving the overall temporal pattern observed in the data. To compare temporal expression programs between conditions, trajectories were standardized by z-scoring across pseudo-time within each gene and condition.

### RNA extraction and qPCR analyses

Testes were dissected, snap frozen in liquid nitrogen and stored at –80°C until use. Total RNA was isolated from whole testes using the RNeasy Mini kit (Qiagen), following the manufacturer’s instructions. Reverse transcription coupled to real-time, quantitative, PCR (RT-qPCR) was performed on 90 ng of total RNA using the Luna® Universal One-Step RT-qPCR Kit (New England Biolabs), according to the manufacturer’s instructions. The primers are listed in Suppl. Table 8. Triplicates were used for each genotype at each stage. The relative transcript levels were determined using the ΔΔ*Ct* method, after being normalized to *Gapdh*.

### Library preparation, sequencing and bioinformatic analysis for poly(A)-RNA-seq

RNA-Seq libraries were generated from 600 ng of total RNA using Illumina Stranded mRNA Prep, Ligation kit and IDT for Illumina RNA UD Indexes Ligation (Illumina, San Diego, USA) according to manufacturer’s instructions. Following poly(A) selection, mRNAs were fragmented at 94°C for 2 minutes. DNA libraries were amplified using 12 cycles of PCR. Surplus PCR primers were further removed by two successive purifications using SPRIselect beads (Beckman-Coulter, Villepinte, France). The final libraries were checked for quality and quantified using Bioanalyzer 2100 system (Agilent technologies, Les Ulis, France). Libraries were sequenced on an Element Biosciences AVITI sequencer as paired-end 150 bases reads. Base calling was performed by the sequencer and Bases2Fastq v.2.3.0 was used to generate FASTQ files. Reads from the present study as well as reads from GEO datasets (GSE41976, GSE41979) were preprocessed using Cutadapt v.4.2 (*57*) in order to remove adaptors, low-quality sequences and reads shorter than 40 bp. Ribosomal RNA sequences were removed using Bowtie 2 v.2.3.5 (*58*) and remaining reads were mapped onto the GRCm39 assembly of the *Mus musculus* genome using STAR v.2.7.10b (*59*). Gene expression was quantified from uniquely aligned reads using STAR v.2.7.10b and gene annotations from Ensembl release 114. Only non-ambiguously assigned reads have been retained for further analyses. Comparisons of interest have been performed using R 4.1.1 with DEseq2 version 1.34.0 (*60*). More precisely, read counts were normalized from the estimated size factors using the median-of-ratios method and a Wald test was used to estimate the p-values. The p-values were then adjusted for multiple testing (*61*). The GSEA was computed using the R package clusterProfiler using ’fgsea’ for GSEA analysis (*25*, *62*). For identification of testicular lncRNA, reads from GEO datasets GSE41976 and GSE41979 were preprocessed as described above. Genes corresponding to significantly overexpressed lncRNAs in *Cnot11^GC-/-^* mutants (adjusted p-values < 0.05 and log2 fold-changes > 0.5) were retained from these datasets. Read counts were normalized using the DESeq2 median-of-ratios method and then divided by the median transcript length (in kb). Heatmaps were generated using these values after log2 transformation, with Euclidean distance and UPGMA clustering. The dendrogram branches were reordered to improve the visual representation of the expression gradient.

### Protein extraction

Protein extracts were prepared from frozen or fresh prepubertal testis, weighed and homogenized in M-PER® Mammalian Protein Extraction Reagent (ThermoFisher Scientific) containing 0.1% (v/v) Halt Protease Inhibitor Cocktail (ThermoFisher Scientific) and 0.1% (v/v) Phosphatase Inhibitor Cocktail (ThermoFisher Scientific). Tissue homogenization was performed using the Precellys Evolution tissue homogenizer (Bertin), 3x 20 seconds pulses at 6,800 rpm were applied with 30 seconds interval. The samples were centrifuged at 1,000g for 10 minutes at 4°C, the supernatant was collected and stored at −80 °C until use. The protein concentrations were determined by the Bradford assay method (ThermoFisher Scientific).

### Western Blot

Proteins for western blot analyses were diluted in Laemmli Sample Buffer (Bio-Rad, Hercules, CA, USA) containing 2.5% (v/v) 2-mercaptoethanol (Sigma-Aldrich) and denaturated at 70 C for 10 minutes. Aliquots of 5-20 µg of protein were loaded in NuPAGE™ Bis-Tris Gels precast polyacrylamide gels (Invitrogen) and the electrophoresis was performed at 80 volts. The proteins were transferred to PVDF Membrane (Bio-Rad) with a Trans-Blot Turbo system (Bio-Rad) at 25 volts for 10 minutes. The membrane was blocked in PBST supplemented with 5% (w/v) powdered milk (Regilait) (PBST-Milk) for 60 minutes and incubated overnight at 4°C in primary antibody solutions diluted in PBST-Milk. The membranes were rinsed three times for 10 minutes in PBST, incubated for 1 hour at RT with the secondary antibody solutions diluted in PBST-Milk. The membranes were rinsed three times for 10 minutes in PBST and revealed in WesternBlot imaging (AmershamTM Imager 600) using the SuperSignal™ West Femto (ThermoFisher Scientific) according to the manufacture’s protocol. The analyses of the band’s signals were done with Image J software (National Institutes of Health, Bethesda, MD, USA).

### Mass-spectrometry and phosphorylation analyses

Proteins were precipitated overnight at 4°C using trichloroacetic acid, pellets were washed twice with 1 ml cold acetone, dried and dissolved in 2 M urea in 0.1 mM Tris-HCl pH 8.5 for reduction and alkylation. Trypsin digestion was carried overnight out at 37°C. For Phospho-peptides were captured by cation exchange chromatography using High-Select Fe-NTA enrichment kit, according to the manufacturer’s protocol. Peptides were analyzed using an Ultimate 3000 nano-RSLC (Thermo Scientific, San Jose California) coupled in line with a quadrupole -orbitrap Exploris 480 via a nano-electrospray ionization source (Thermo Scientific, San Jose California) and the FAIMS pro interface. Less than 200 ng tryptic peptides were loaded on a C18 PepMap100 pre-column and processed for LC-MS/MS analysis using standard methods.

Proteins were identified with Proteome Discoverer 2.5 software (Thermo Fisher Scientific) and *Mus musculus* proteome database (Swissprot, reviewed, release 2025_04_18). Precursor and fragment mass tolerances were set at 10 ppm and 0.02 Da respectively, and up to 2 missed cleavages were allowed. Oxidation (M), Acetyl (Protein N-term) and Phosphorylation (S, T, Y) were set as variable modification, and Carbamido-methylation (C) as fixed modification. Peptides and proteins were filtered with a false discovery rate (FDR) at 1%, rank 1. Proteins were quantified with a minimum of 1 unique peptide based on the XIC (sum of the Extracted Ion Chromatogram). The quantification values were exported in Perseus for statistical analysis involving a log2 transform, imputation, normalization (*63*). The GO term analysis was computed using the R package clusterProfiler (*25*).

### Statistical analysis

Statistical analyses were performed with GraphPad Prism (v11) using an unpaired Student’s *t*-test. Percentage (ratio) data were subjected to an arcsine (angular) transformation before analysis. Statistical significance was set at *p* < 0.05.

## ACKNOWLEDGMENTS

We thank Marius TELETIN, Manuel MARK, Joseph SIBLINI, and Bertrand SERAPHIN for the scientific discussions we had and for all the advices they provided. We also thank Isia WISSELMAN for the help.

## AUTHOR CONTRIBUTIONS

Conceptualization: N.B.G., F.M.

Methodology: N.B.G., F.M., G.P.

Investigation: G.P., K.K., N.V., B.F., M.K., B.M., M.J., D.P.

Visualization: N.B.G., G.P., K.K., D.P.

Supervision: N.B.G.

Writing – original draft: G.P., K.K.

Writing, review & editing: G.P., F.M., N.V., S.N., N.B.G.

## DATA, CODE, AND MATERIALS AVAILABILITY

This paper does not report original code and did not generate new materials. Single-cell RNA-seq and poly(A)-RNA-seq data have been deposited at NCBI GEO (see below). All data and code needed to evaluate and reproduce the conclusions in the paper are present in the paper. Methods modified from some other sources are cited in Materials and Methods. Any additional information required to reanalyze the data reported in this paper is available from the lead contact upon request.

## DATA AVAILABILITY

Single-cell and poly(A)-RNA-seq are available at the GEO database (GSE349689 and GSE349969). This study did not generate original code. Data analyses only used publicly available tools.

## Supplementary materials

Supplementary Figures S1 to S8 (single PDF file) Supplementary tables S1 to S8 (8 individual .xlsx files)

