## Supplementary Figures for "The CNOT11 subunit of the mRNA deadenylation complex CCR4-NOT is required for metaphase I during male meiosis in the mouse"


Giulia PERROTTA *et al.*

Corresponding author. Norbert B. GHYSELINCK (norbert@igbmc.fr)


**This PDF file includes:**

Figs. S1 to S8

**Other Supplementary Material for this manuscript includes the following:**

Tables S1 to S8

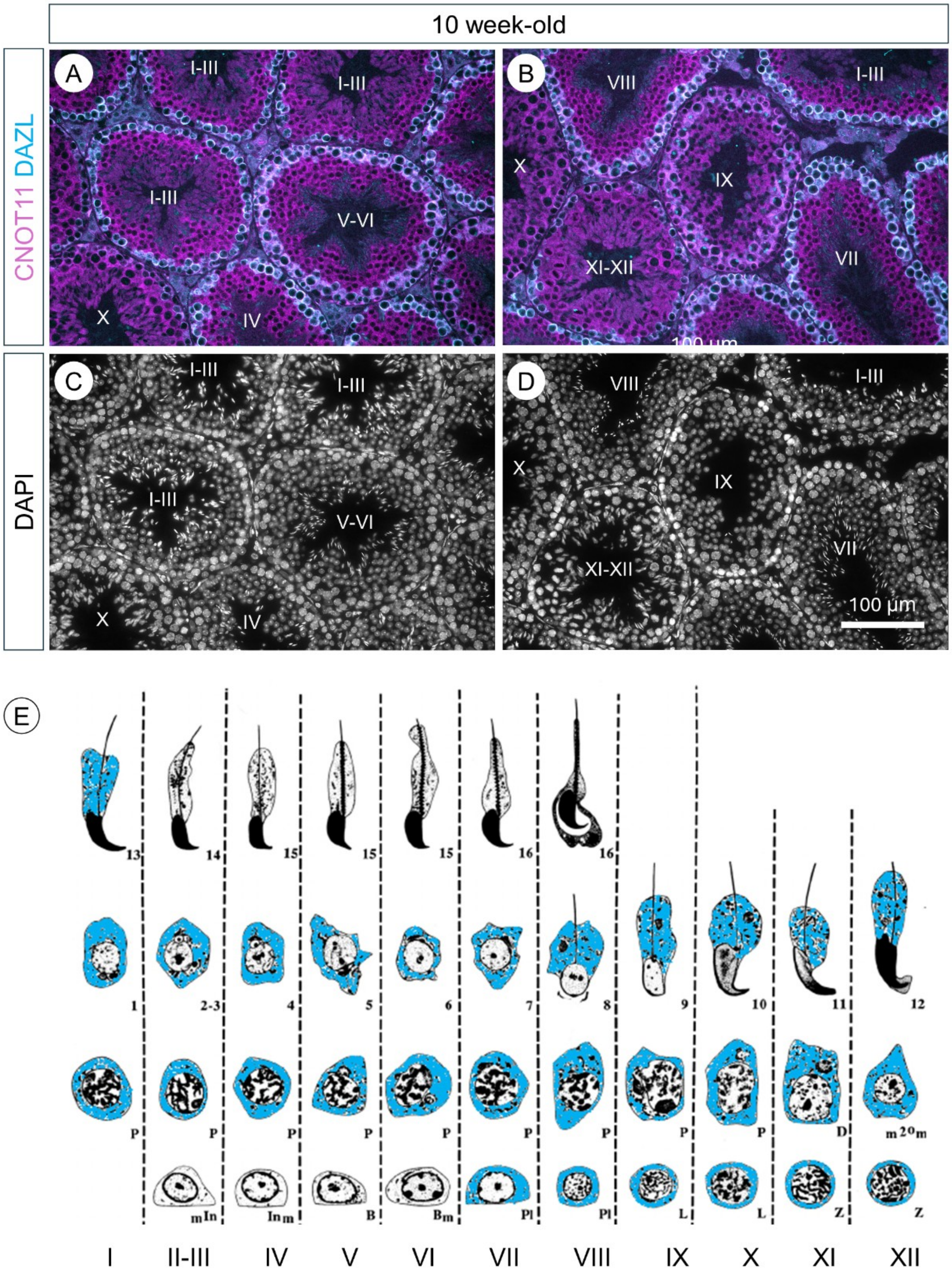


**Figure S1.** (A-D) Detection of CNOT11 (magenta signal), DAZL (cyan signal) and DAPI on histological sections from 10 weeks-old control testis. (E) Schematized representation of CNOT11 expression in the cytoplasm germ cells, from preleptotene to stage 13 spermatids. Scale bar (in D): 100 µm (A-D).

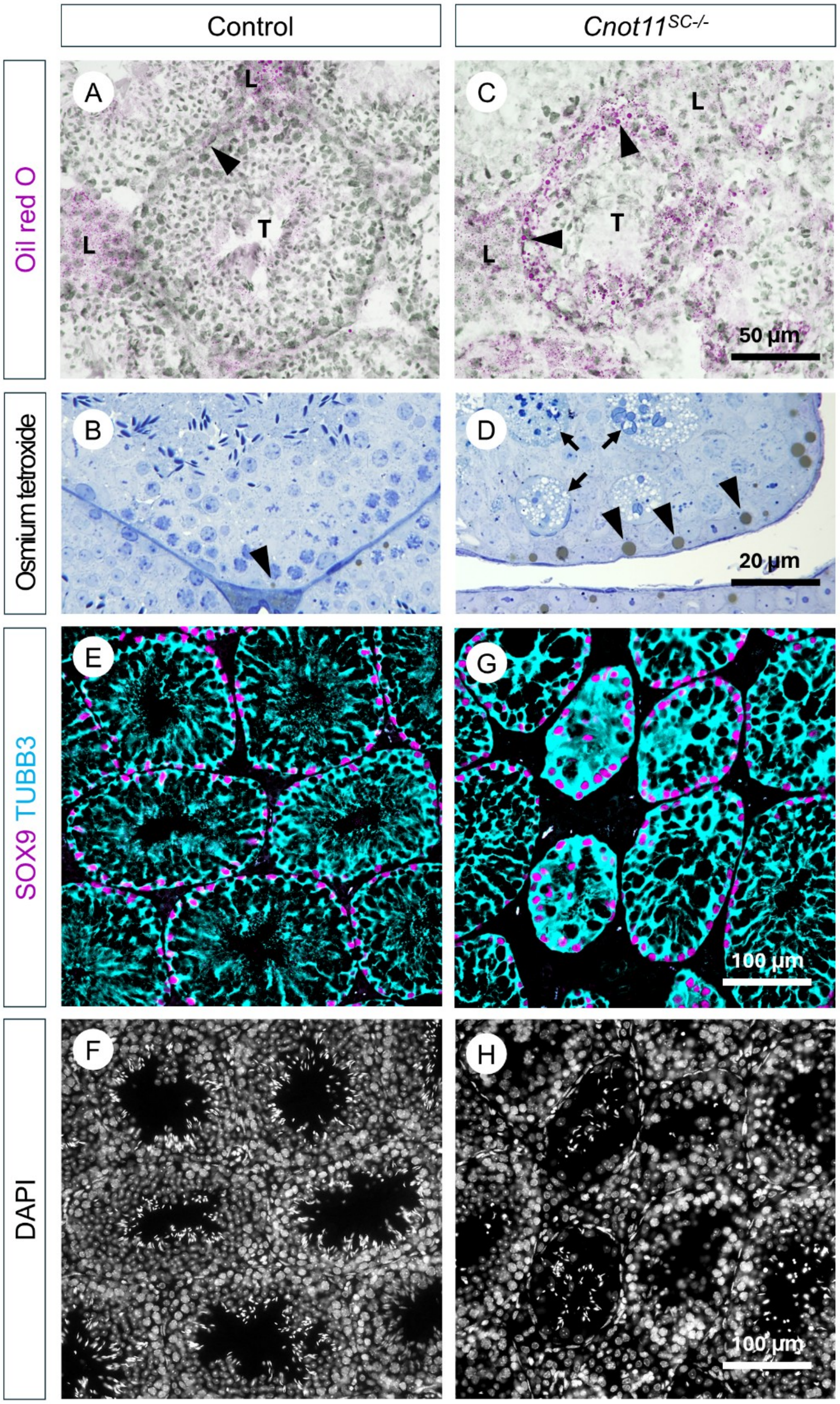


**Figure S2.** (A-D) Visualization of lipid droplets on histological sections from 8 weeks-old control and $Cnot11^{SC-/-}$ testes. (A, C) Oil red O staining showing neutral lipids (magenta signal) in control (A) and $Cnot11^{SC-/-}$ (C) testes. In controls, lipid droplets are mainly detected outside the seminiferous tubules, in Leydig cells. In mutants, large lipid droplets were detected inside the seminiferous tubules. Note that the Haris hematoxylin nuclear counterstain was converted in gray color. (B, D) Toluidine blue and osmium tetroxide staining showing much larger lipid droplets in $Cnot11^{SC-/-}$ (D) than in control (B) testes (gray dots, arrowheads). They are located at the base of the seminiferous epithelium, in the cytoplasm of Sertoli cells. (E-H) Detection of SOX9 (magenta signal), TUBB3 (cyan signal) and DAPI (gray signal) on histological sections from 8 weeks-old control (E,F) and $Cnot11^{SC-/-}$ (G,H) testes. Legend: L, Leydig cells; T, seminiferous tubule; arrows point germ cell syncytia; arrowheads point to lipid droplets.

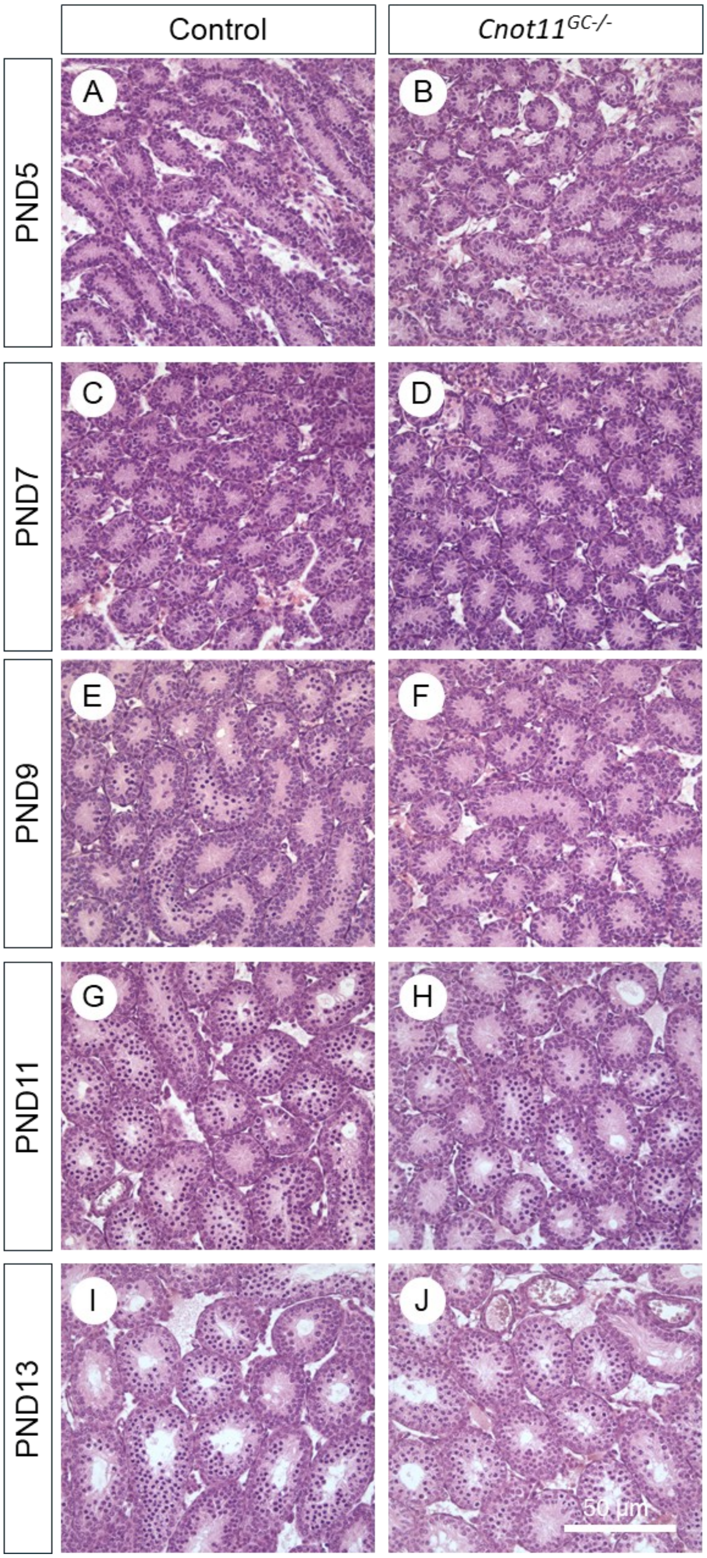


**Figure S3.** (A-J) H&E stain showing histology of control (A,C,E,G,I) and $Cnot11^{GC-/-}$ (B,D,F,H,J) testes during the first round of spermatogenesis at PND5 (A,B), PND7 (C,D), PND9 (E,F), PND11 (G,H) and PND13 (I,J). Scale bar (in J): 50 μm (A-J).

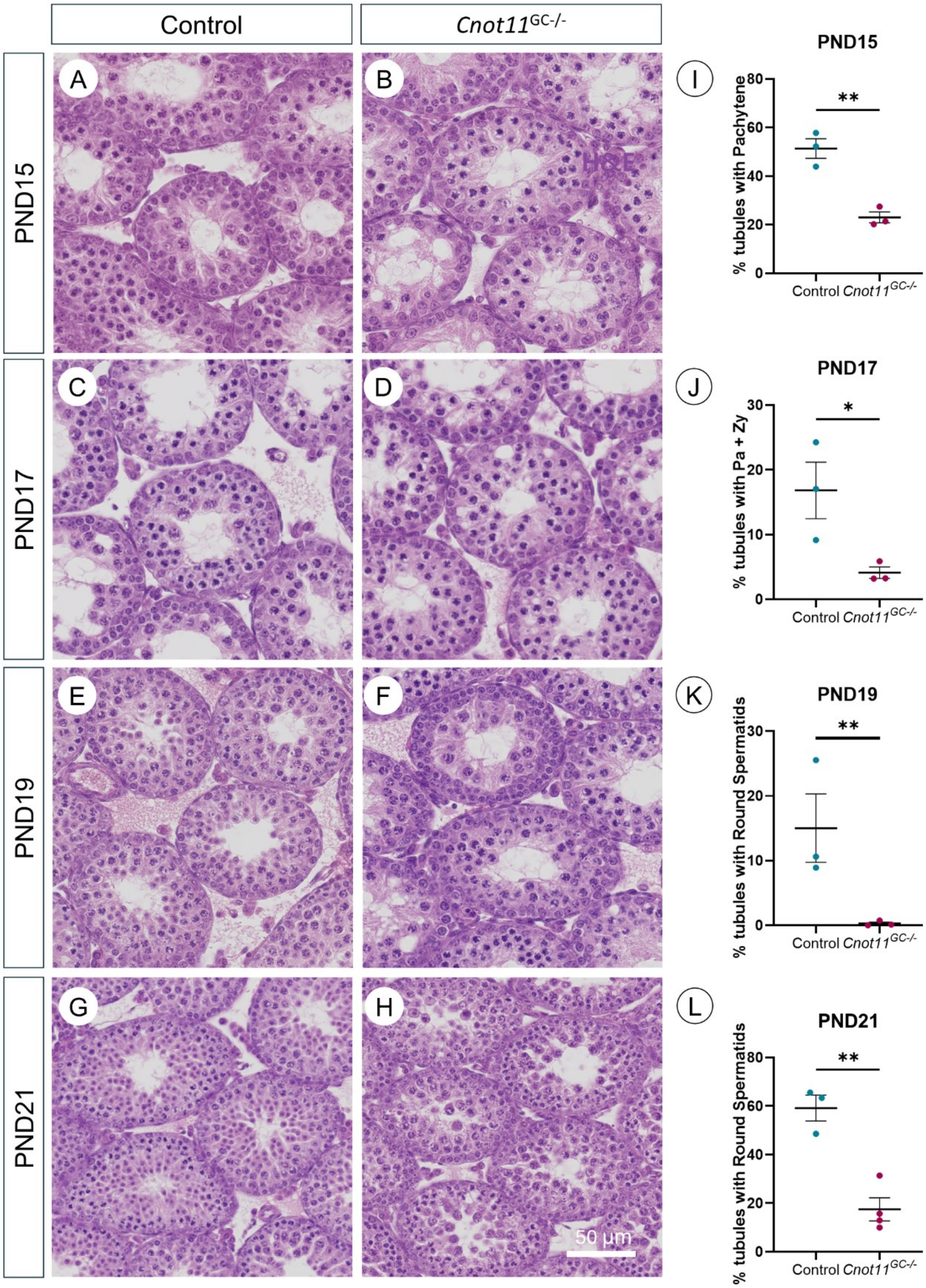


**Figure S4.** (A-H) H&E stain showing histology of control (A,C,E,G) and $Cnot11^{GC-/-}$ (B,D,F,H) testes during the first round of spermatogenesis at PND15 (A,B), PND17 (C,D), PND19 (E,F) and PND21 (G,H). (I) Percentages of tubules containing pachytene spermatocytes at PND15. (J) Percentages of tubules containing pachytene cells (first round of spermatogenesis) associated with zygotene spermatocytes (second round of spermatogenesis) at PND17. Percentages of tubules containing round spermatids at PND19 (K) and PND22 (L). Two-tailed unpaired Student’s *t*-tests after angular transformation. Mean ± SEM; *, $p$-value $< 0.05$; **, $p$-value $< 0.01$. Scale bar (in J): 50 µm (A-J).

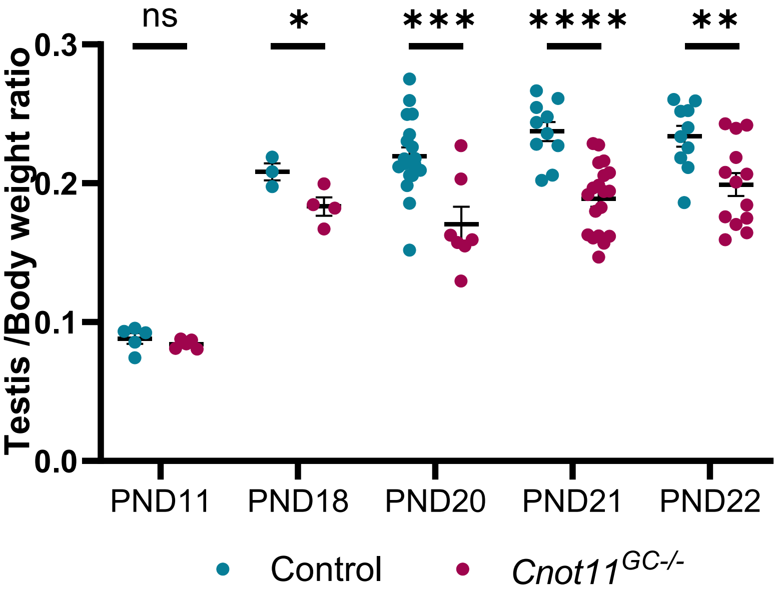


**Figure S5.** Ratio between testicular and body weights in control or $Cnot11^{GC-/-}$ males from PND11 to PND22. Two-tailed unpaired Student’s *t*-tests after angular transformation. Mean ± SEM; ns, not significative; *, $p$-value < 0.05; **, $p$-value < 0.01; ***, $p$-value < 0.001; ****, $p$-value < 0.0001.

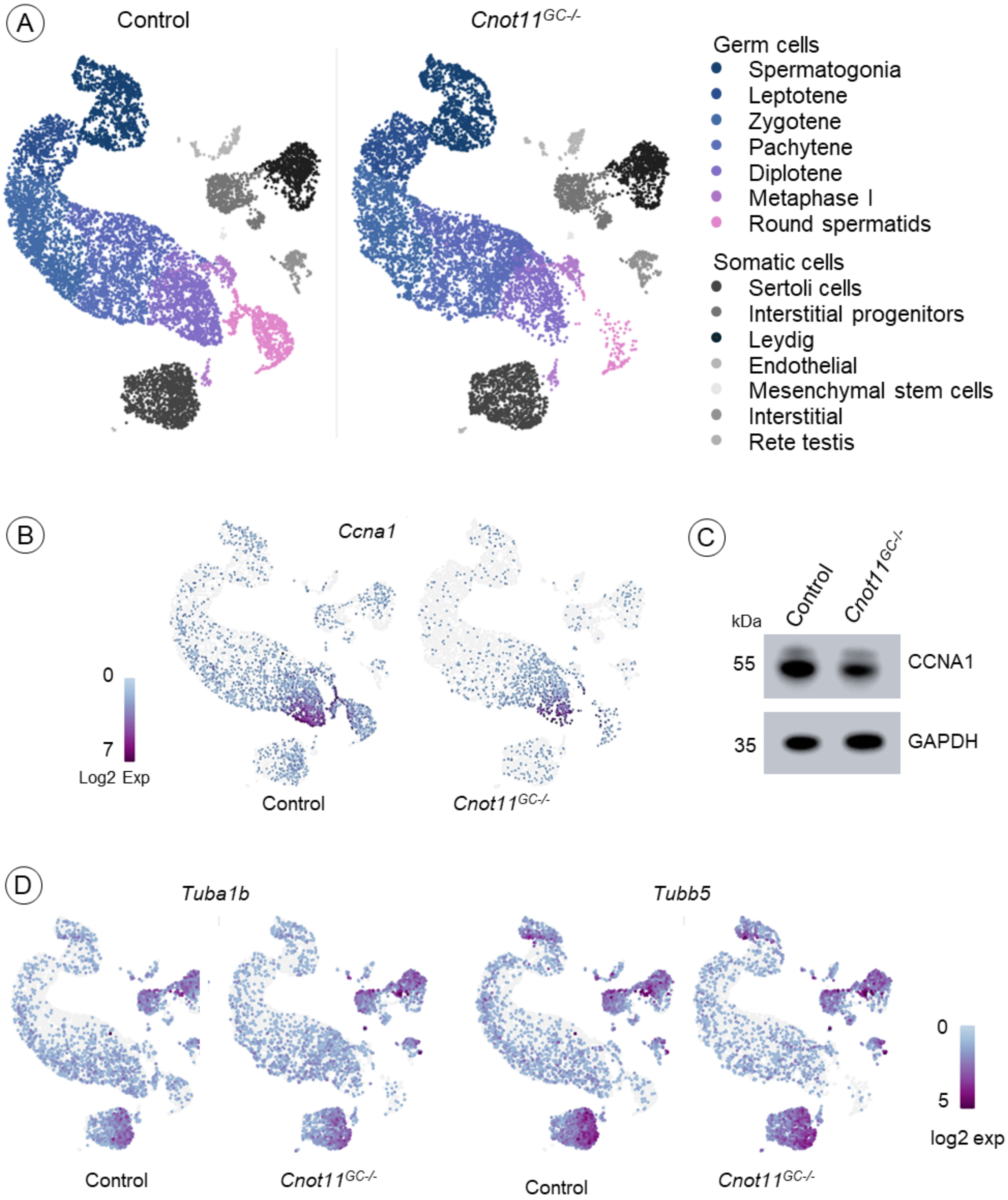


**Figure S6.** (A) UMAP plot of transcriptome from control and $Cnot11^{GC\text{-/-}}$ testicular cells with the annotated germ cells and somatic cells clusters. (B) *Ccna1* expression projected on the scRNA-seq UMAP of control and $Cnot11^{GC\text{-/-}}$ testes. The colour intensity (from light blue to violet) indicates the log2 expression (ranging from 0 to 7). (C) Detection of CCNA1 and GAPDH in protein extracts from control and $Cnot11^{GC\text{-/-}}$ whole testes. (D) *Tuba1b* and *Tubb5* expression projected on the scRNA-seq UMAP of control and *Cnot11*$^{GC-/-}$ testes. The colour intensity (from light blue to violet) indicates the log2 expression (ranging from 0 to 5).

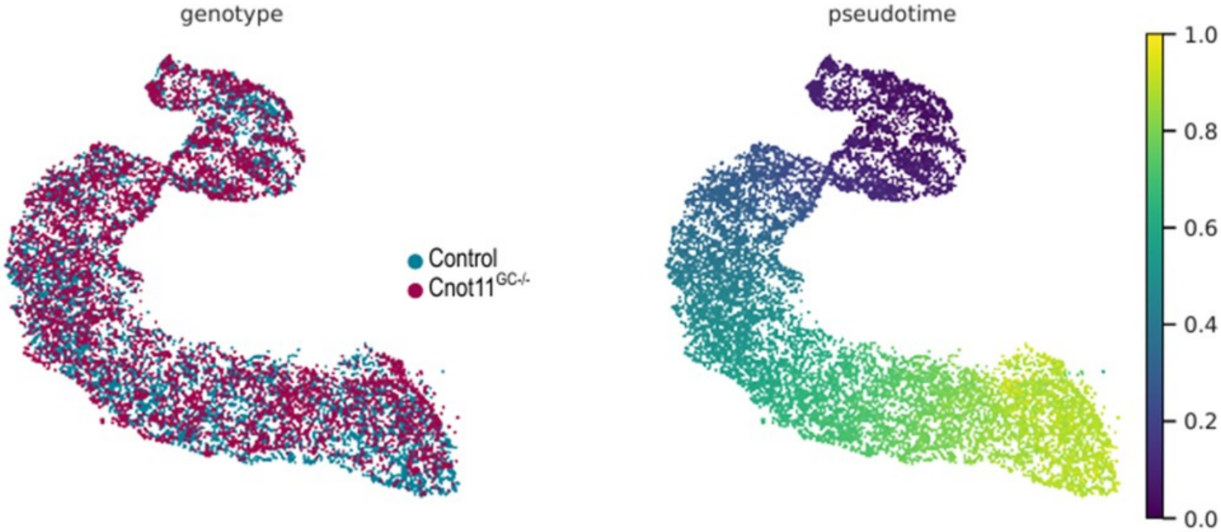


**Figure S7.** Pseudotime for control and *Cnot11*$^{GC-/-}$ spermatogonia, spermatocytes and round spermatids progression overlaid on UMAP projection.

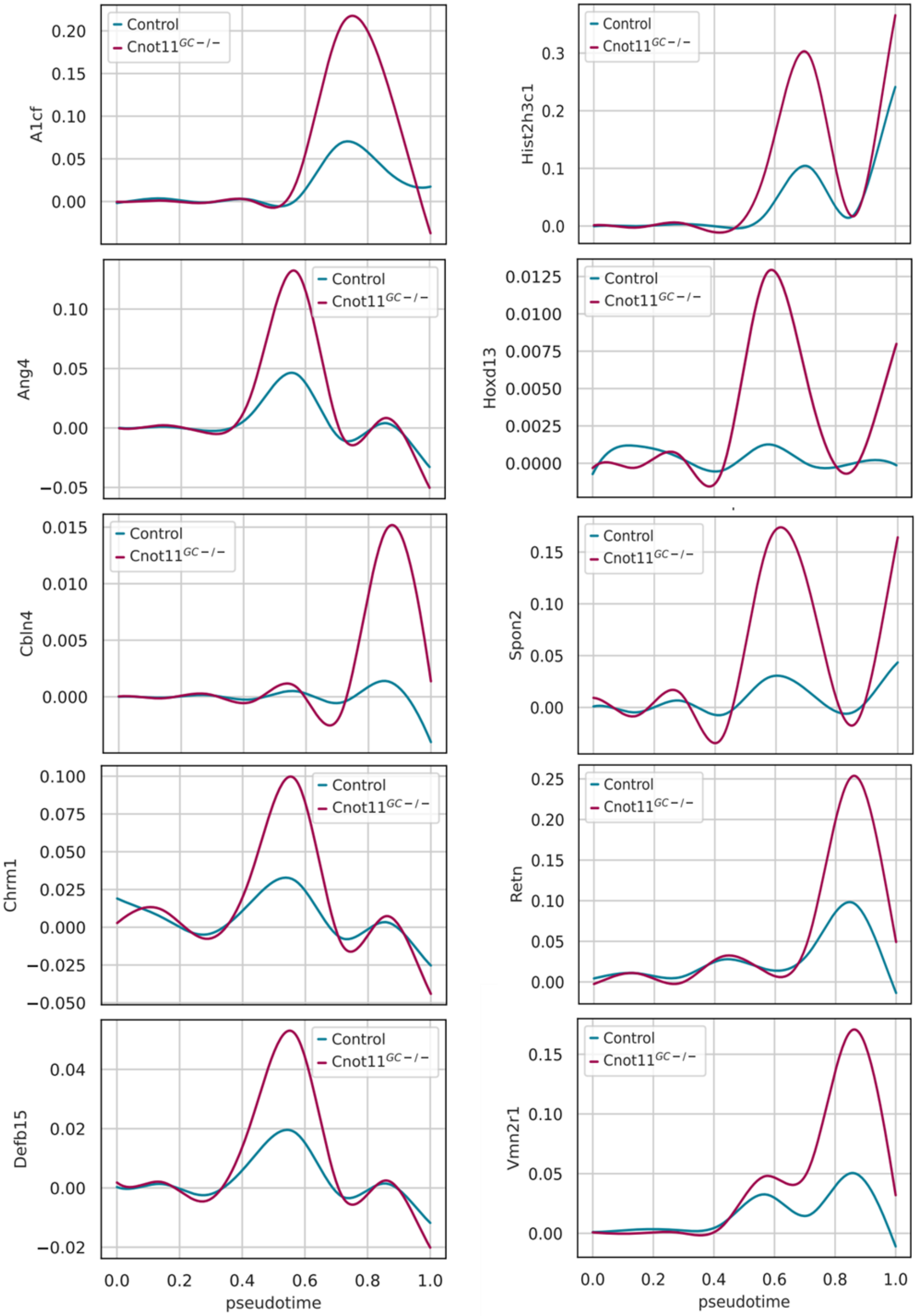


**Figure S8.** Fitted plot of scaled expression along pseudo-time of genes with the indicated names, in control (blue line) and $Cnot11^{GC-/-}$ (purple line) spermatocytes. *A1cf*, APOBEC1 complementation factor (binds to APOB mRNA for its deamination); *Ang4*, angiogenin, ribonuclease A family, member 4 (promotes endothelial cell survival, migration and angiogenesis); *Cbln4*, cerebellin 4 precursor protein (synaptic organizer in specific subsets of neurons); *Chrm1*, cholinergic receptor, muscarinic 1 (acetylcholine receptor transducing phospho-inositol turnover); *Defb15*, defensin beta 15 (antibacterial activity); *Hist2h3c1*, H3 clustered histone 14 (variant of histone H3 involved in microphthalmia); *Hoxd13*, homeobox D13 (transcription factor that provides positional identities along the anterior-posterior axis); *Spon2*, spondin 2 extracellular matrix protein (promotes outgrowth of hippocampal embryonic neurons); *Retn*, resistin (hormone suppressing uptake into adipose cells); *Vmn2r1*, vomeronasal 2, receptor 1 (putative pheromone receptor).
